# A Spatiotemporal Code for Cognitive Flexibility in the Mid-Posterior Cerebellar Cortex

**DOI:** 10.64898/2026.11.25.769190

**Authors:** Madelyn M. Hjort, Laurentiu S. Popa, Samantha M. Mermelstein, Kaylie N. Lammi, Timothy J. Ebner

**Affiliations:** Department of Neuroscience, University of Minnesota Twin-Cities

## Abstract

Cognitive flexibility is the critical ability to adapt behavior in changing environments. Although traditionally associated with the prefrontal cortex, behavioral, lesion, and functional imaging evidence suggests the cerebellum contributes to cognitive flexibility. To test the cerebellum’s role at the circuit level, we paired widefield calcium imaging of single-cell Purkinje cells with a cognitive flexibility task and computational behavioral model. We find mid-posterior Purkinje cells encode all reinforcement learning parameters needed to produce flexible behavior, including specific representations for contingency degradation (CD) and enhancement (CE). Comparing somatic and dendritic encoding reveals a significant bias towards integrative multi-trial CD and CE representations in somas over long timescales, while dendrites encode more single-trial reward prediction errors. Activating lobule VIa, the region with strongest CD flexibility encoding, with patterned photostimulation causally expedites CD behavior. These results establish that the cerebellum extends beyond its canonical motoric functions to act as an important coordinator of cognitive flexibility behavior.

## INTRODUCTION

Cognitive flexibility, the ability to adapt behavioral strategies in changing environments, is critical for humans and animals^1–4^ to modify relationships between predictors and outcomes. An inability to adapt can lead to perseveration on a previously viable strategy when it becomes outdated in a dynamic landscape. Impaired adaptation to enhanced (CE) or degraded (CD) contingencies is a symptom of many psychiatric disorders^5–8^, with limited treatments. Canonically, the prefrontal cortex is strongly associated with the flexibility process because it activates during flexible behavior in both humans and animals^9–12^. Reductions in prefrontal activity are associated with inflexibility, and transient or permanent prefrontal lesions impair flexibility behavior^13–19^. Recent work demonstrates that the medial prefrontal cortex (mPFC) encodes and drives flexible learning during contingency degradation (CD)^19^. However, mPFC inhibition only results in a modest, but significant, impairment in CD behavior and the mPFC also does not have a strong CE representation, signifying that prefrontal cortex is not the sole arbiter of flexible signaling in the brain.

Although traditionally associated with refining control of movement, the cerebellum has emerging roles in the cognitive domain^20–23^. Bidirectional pathways between the cerebellum and cerebral cortex provide the anatomical substrate for the cerebellum’s involvement in a host of cognitive and executive processes^21–25^. Like mPFC, human fMRI mapping implicates the mid-posterior cerebellar cortex in flexible behavior^26–28^. This link is further strengthened by the cerebellar cognitive effective syndrome due to disorders in the cerebellar posterior lobe that is characterized by disordered working memory, executive function, abstract reasoning, and emotional control^29,30^. Major psychiatric illnesses with flexibility deficits, including autism spectrum disorder, schizophrenia, and mood disorder, are associated with cerebellar pathology^5,31–34^. Several cerebellar ataxias present with disordered cognitive functioning, including impaired cognitive flexibility^35–37^. Inhibiting large regions of the cerebellar cortex for hours in rodent models impairs the ability to perform even simple flexibility tasks^38^. These results suggest that the cerebellum has a central role in flexibility behavior and may be a viable intervention target to modulate flexible behavior. However, previous studies have been primarily based on functional imaging modalities, pathology, and lesions. Consequentially, the field lacks a fundamental understanding of *how* the cerebellum encodes cognitive flexibility at the neuronal level, including the exact parameters represented, their specific locations, and precise timing. This information is needed to understand the cerebellum’s role in flexibility behavior and to test if spatiotemporally precise modulation of cerebellar circuitry could be used to enhance cognitive flexibility behavior.

Therefore, we sought to characterize cognitive flexibility encoding in Purkinje cells, the primary output neurons of the cerebellar cortex, and causally link cerebellar signaling to changes in cognitive flexibility behavior. Specifically, the study was designed to determine where, when, and how the mid-posterior cerebellar cortex contributes to cognitive flexibility behavior, testing the hypothesis that Purkinje cells encode the information needed to implement reinforcement learning, and these cerebellar representations causally drive cognitive flexibility behavior.

We employ a widefield imaging approach to monitor the activity of Purkinje cell somas and dendrites across several mid-posterior cerebellar folia^39,40^. Pairing a Pavlovian reversal learning task with a validated reward prediction learning model based on a modified Rescorla-Wagner reinforcement learning framework provides an accurate description of task behavior^19^ and robust quantification of cognitive flexibility encoding^19^. Both Purkinje cell somas and dendrites encode all parameters of the flexibility model, including Value, RPE, and the flexibility signals, CD and CE, as well as task specific parameters. Reinforcement and flexibility encoding are mapped differentially across several folia. Purkinje cell somas exhibit greater spatial integration of variables and encoding of aggregative flexibility signals over longer times compared to dendrites. Leveraging somatic variable encoding maps and long-timescale encoding informed spatially patterned optogenetic activation of flexibility-encoding cerebellar subregions to drive behavioral flexibility. This establishes a causal connection between cerebellar signaling and flexibility. Together these results substantiate the hypothesis that the cerebellum has a central role in flexibility behavior by providing the underlying reinforcement learning computations needed to causally modulate flexible behavior.

## RESULTS

### Purkinje cell recordings across lobules quantify cerebellar activity during cognitive flexibility behavior

A robust behavioral task is required to dissect cerebellar encoding during flexible behavior. We trained head-fixed mice (**Fig. 1a**) on a Pavlovian reversal task, with 1.5s delivery of four neutral odor cues with neutral valence that signal either high (85%) or low (15%) probability for a 2.5 µL 10% sucrose reward following a 1s trace interval (**Fig. 1b**). Following mastery of the initial odor contingencies, mice experience a single contingency reversal, in which one cue undergoes contingency degradation (CD) as it transitions from high to low reward probability (H→L), and simultaneously another cue undergoes contingency enhancement (CE) from low to high probability (L→H). Two cues (H→H, L→L) do not reverse and serve as internal controls. Anticipatory licking, which occurs between cue and reward delivery (**Fig. 1c**) and has been established to correlate with value estimates^19,41,42^, quantifies animal performance during adaptation to the new contingencies. The reversal is not pre-indicated to the animals, so anticipatory licking towards reversed cues takes time to change (**Fig. 1c**) but eventually re-stabilizes (**Fig 1d**), with significant changes in cue-evoked anticipatory licking encompassing decreases for H→L and increases for L→H, but not for H→H and L→L (**Fig. 1e**). Together, the changes to learned contingencies (H→L and L→H) comprise cognitive flexibility, with behavioral change encompassing increased anticipatory licking for the L→H reversal and decreased anticipatory licking for L→H (**Fig. 1f**).

**Figure 1:**
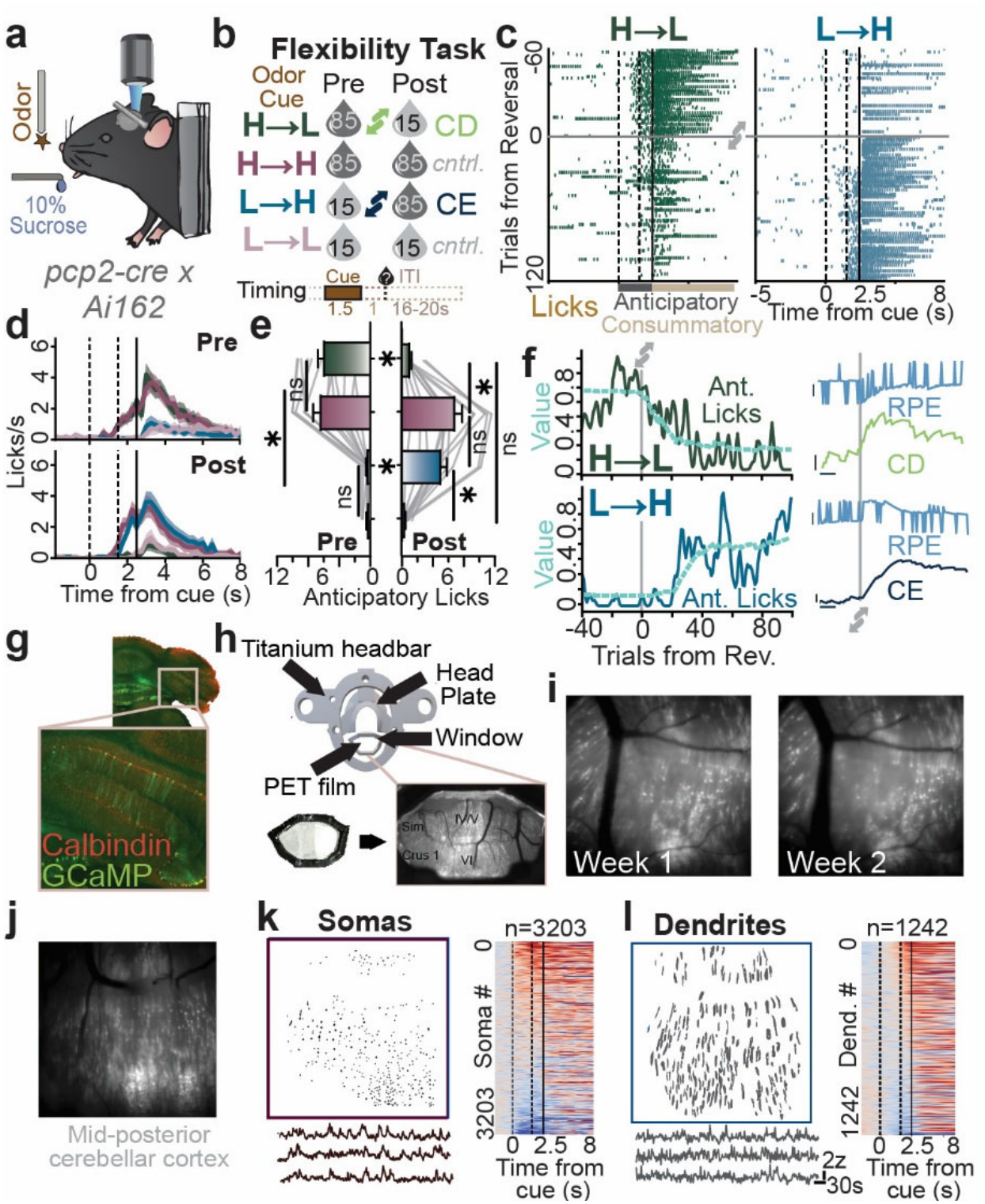
Purkinje cell recordings in the mid-posterior cerebellum during a cognitive flexibility task. **a.** Head-fixed mice received odor cues and sucrose rewards during **b.** a Pavlovian reversal flexibility task. **c.** Example lick rasters for the reversed H→L and L→H cues. Learning in this task is quantified using licking in the indicated anticipatory period. **d.** Example average lick traces (mean +/-SEM) demonstrate shift in lick patterns before and after reversal, with similar trajectories within high or low value cues. **e.** Within the population of mice, there was a significant change in licking for the reversed cues, while control cues remained constant (Two-Way ANOVA F(3,96)=21.34, p<0.0001. See **Supplementary Table 1** for Bonferroni multiple comparisons). For more quantification of this task, see Hjort et al. 2026^19^. **f**. The anticipatory lick trajectories (solid line) for each cue can be fit with the meta-RPE value model (teal dashed line), which also produces reward prediction error (RPE, light blue, right) and flexibility-associated^19^ meta-reward prediction error (CD-light green, CE-dark blue) signals. These signals act as predictors for the encoding generalized linear model (GLM). **g.** Mice performed the task with simultaneous single photon calcium imaging. The *pcp2-cre x Ai162* strategy generated sparse expression of the calcium indictor GCaMP6s in cerebellar Purkinje cells (validated with calbindin expression), **h.** which we longitudinally recorded by implanting a transparent polymer window over the mid-posterior cerebellum (adapted from Streng et al. 2025). **i**. This visualizes populations of Purkinje cells over weeks. **j**. We first extracted somatic ROIs from each field of view. **k**. This approach yielded a total of n=3203 somas from n=13 mice, with differential activity over time visible in their PSTH. **l.** We also extracted dendritic ROIs from the same planes in n=12 mice. Like the somas, the 1242 dendrites we recorded have varying temporal activity.

Using a recently established computational model of this behavior^19^, we calculated the predicted Value, RPE, and meta-RPE flexibility signals for contingency degradation (CD) and enhancement (CE) for each mouse on each cue (**Fig. 1f**). The addition of the meta-RPE variables to the model provides an integration of RPEs over trials that improves model accuracy by accounting for the lag between the change in the anticipatory licking relative to the task change in contingencies, and can represent cognitive flexibility^19^. When paired with neural data, this allows selective dissociation of CD (H→L) and CE(L→H) forms of flexibility alongside Value, RPE, Cue, Lick, Reward, and No Reward (NR) encoding.

Pairing sparse expression of the calcium indicator GCaMP6s in Purkinje cells in *pcp2-cre*^43^ *x Ai162* mice^44^ (**Fig. 1g**), a large transparent cranial window (**Fig. 1h**), and widefield single-photon calcium imaging, allows longitudinal profiling of the activity of Purkinje cell populations during flexible behavior across days and weeks (**Fig. 1i**). The wider axial resolution of a given single-photon imaging plane (**Fig. 1j**) facilitates simultaneous imaging of Purkinje cell somatic activity (**Fig. 1k**) alongside their dendritic inputs (**Fig. 1l**) in the same mouse during flexible behavior. For each soma and dendrite ROI extracted (via suite2p and overlapping the structural and functional criteria, respectively, see Methods), the time course of calcium signal within these ROI was neuropil corrected to account for contaminating background fluorescence, and then tested for model predictor encoding in subsequent analysis.

### Purkinje cells across the mid-posterior cerebellum encode all task and reinforcement learning parameters during cognitive flexibility

Generalized linear modeling (GLM) uncovers the encoding of the somatic and dendritic activity in relation to the model predictors: Cue, Lick, Reward, No Reward, Value, RPE, CE, and CD. Given the widespread multimodal coding across the brain, the cerebellum’s established role in motor control, and that learning in the task is quantified via changes in licking, careful dissociation of cognitive from sensorimotor variables is crucial. Since the GLM evaluates significant encoding of each variable within the context of other variables by comparing the complete model to when a single predictor is left out (see Methods), a given Purkinje cell soma or dendrite is defined to have significant encoding of a variable only if the left-out model is significantly worse than the original. Next, we examined the extent, spatial location, and temporal profile of the encoding for each predictor to assess how cerebellar Purkinje cells might implement reinforcement learning during cognitive flexibility.

Both the populations of somas and dendrites encode all the model predictors in varying proportions. Across the population, individual Purkinje cell somas (**Fig. ED1a&b)** encode Cue (**Fig. ED2a&b**), Lick (**Fig. ED2a&c**), Reward (**Fig. ED2a&d**) and No Reward (**Fig. ED2a&e**) but also the reinforcement learning predictors including Value, RPE, CE and CD (**Fig. ED2f**). Purkinje cell dendrites also encode all model predictors to varying degrees and locations (**Fig. ED3**). Cue, Lick, Reward, and No Reward display significant modulation for both somas (**Fig. ED2b-e**) and dendrites (**Fig. ED3b-e**) during the relevant time windows, supporting that the GLM provides reliable separation of variable encoding. The imaging approach, behavior paradigm, and computational model demonstrate that Purkinje cells in the mid-posterior cerebellum encode the entire spectrum of information needed for reinforcement learning.

### Spatial encoding of flexibility variables across the cerebellar cortex

With the goal of modulating cerebellar processing to expedite flexible behavior, it is not only necessary to evaluate *if* Purkinje cells encode reinforcement learning parameters during cognitive flexibility, but *where* this encoding is localized. Towards this end, we registered (**Fig. 2a**) Purkinje cell somas that encoded any of the GLM variables (**Fig. ED1b**) to a vasculature-based map of the cerebellar cortex (**Fig. ED2a&f**). This generated a spatial density map of the relative proportion of parameter encoding across the cerebellar cortex (**Fig. 2b**). While Purkinje cell somas across the mid-posterior cerebellum encode all task and reinforcement learning variables, their relative proportions and spatial distributions are not uniform. The most strongly encoded and spatially concentrated variables are CD, Value, and Lick, with CD localized in lobule VIa, Value and CE concentrated in lobule VIb, and high levels of Lick throughout several folia including Crus I (**Fig. 2b&c**). When evaluating the lobule level encoding for each mouse separately (**Fig. 2c, ED1a&b**), the same pattern emerges, with enhanced CD signaling in lobule VIa, and Value/CE in VIb. The strong Purkinje cell soma encoding of reinforcement learning signals in different folia, especially the robust CD flexibility signal in lobule VIa, suggests that the cerebellar cortex plays an active role in reinforcement learning during cognitive flexibility.

**Figure 2:**
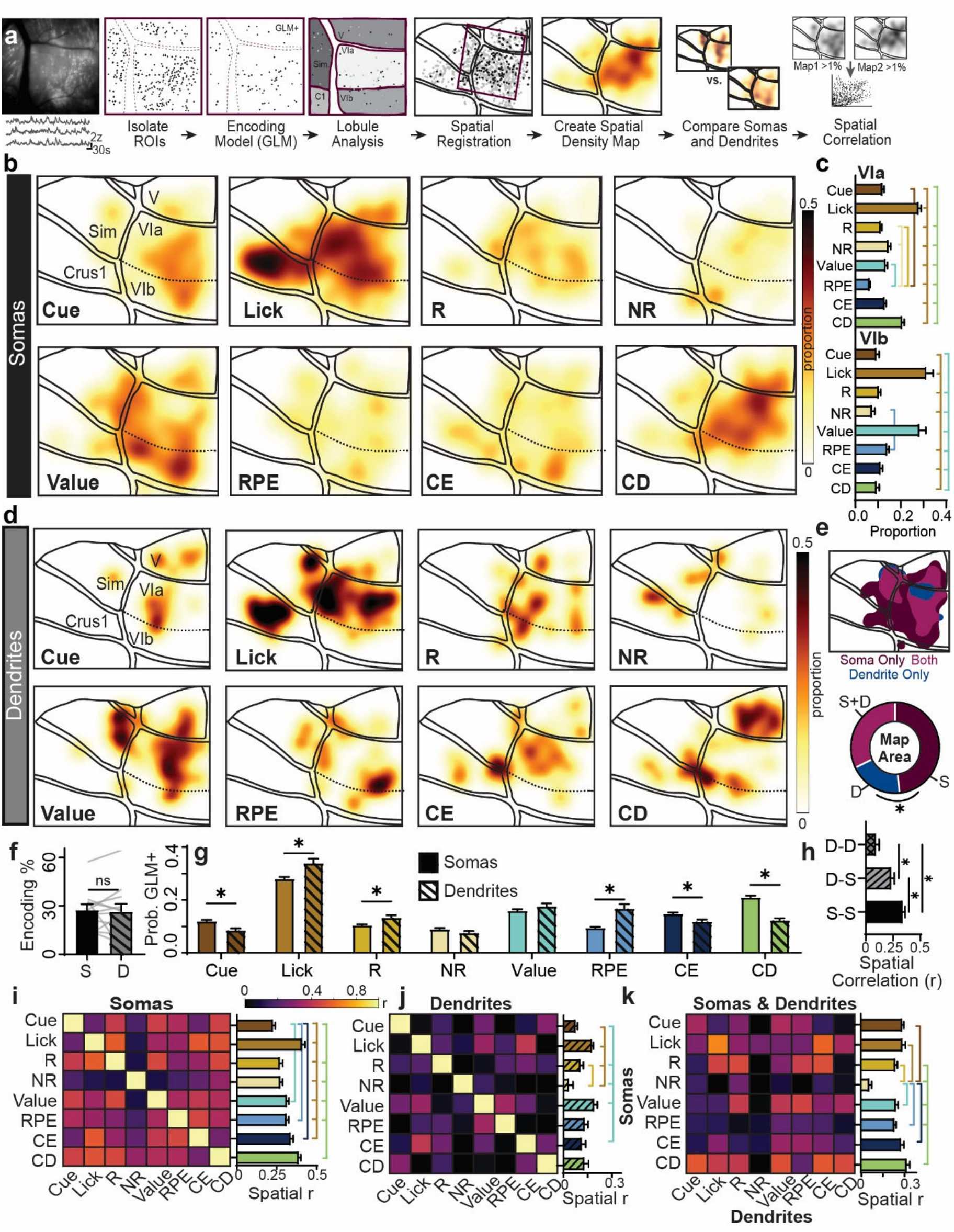
Purkinje cell somas and dendrites differentially encode flexibility parameters. **a**. Schematic of analysis process. **b**. Spatial density maps from registered encoding somas across n=13 animals. **c**. Lobule analysis reveals different coding repertoires in lobule VIa and VIb (for full analysis, see ***Fig. ED1***). **d**. Dendritic spatial encoding maps, like ***2b***. **e**. Comparison of dendritic and spatial map footprints for each variable reveal a significantly enriched soma-only area compared to dendrite only (One-way ANOVA, F(2,21)=4.605, p=0.0220). **f**. A comparable proportion of somatic and dendritic ROIs displayed parameter encoding (Paired t-test t=0.6360, df=11, p=0.5378), though (**g**) this encoding is differentially biased within the two compartments (Two-Way ANOVA F(7,8696)=29.75, p<0.0001). **h.** When considering spatial correlations across somatic (S-S), dendritic, and soma-dendrite (S-D) encoding, dendritic representations are least spatially correlated with each other, followed by dendrite-soma, and with soma-soma correlations displaying the largest overlap between parameters (One-Way ANOVA w/ Bonferroni post-hoc correction, F(2,173)=27.72, p<0.0001, S-S vs S-D p=0.0038, all others p<0.0001). **i**. When specifically considering somatic spatial encoding, alongside lick representations, the CD map is the most correlated with other variables during the flexibility task, followed closely by the CE map. (With ***2j&k,*** Two-Way ANOVA F(14,1992) = 8.519, p<0.0001). Colored lines indicate significant post-hoc comparisons for each variable. **j**. In contrast, dendritic spatial correlations were relatively low overall, with a bias toward multiplexed lick and value representations **k**. Spatial correlations between dendritic and somatic maps. CD encoding displayed the largest somatic overlap with dendritic variables, followed by CE, cue and lick. Together, this suggests that somas may integrate and combine multiple representations from dendritic inputs, with a bias towards multi-trial error flexibility variables including CD. Abbreviations: S=Soma, D=Dendrite. For all Two-Way ANOVA Bonferroni multiple comparisons, see **Supplementary Table 1**.

If Purkinje cells are actively participating in the flexibility process, not just transmitting signals from upstream inputs, comparing dendritic versus somatic encoding should reveal evidence of signal transformation from input to output (i.e., dendrites to somas). Repeating the GLM analysis and spatial registration process (**Fig 2a**) for dendritic ROIs (**Fig. ED3a&f**), produces dendritic encoding maps (**Fig. 2d**) for comparison to the somatic maps (**Fig. 2e&f**). Like Purkinje cell somas, dendrites also encode all model variables with non-uniform spatial distribution, but different spatial footprints and relative proportions (**Fig. 2d-f).**

For each variable, the Purkinje cell dendritic representations are largely contained within the somatic representations (**Fig. 2e**, **Fig. 2b vs. 2d**), and the overall proportion of dendritic encoding is comparable to their somatic counterparts (**Fig. 2f**). However, the relative encoding of parameters differs. While somas and dendrites exhibit comparable levels of Value coding, dendrites have significantly less meta-RPE representation for both CE and CD, but more RPE encoding (**Fig. 2g**). Since RPE is integrated over multiple trials to generate meta-RPE signaling, this implies that Purkinje cell somas aggregate incoming single-trial RPE signaling from dendrites to promote flexible behavior. Also consistent with a signal transformation weighted towards value-driven flexible learning in Purkinje cell somas, dendrites have comparatively more basic task representations, including Lick and Reward signaling, while somatic representations are biased towards more complex, integrative variables like, CE and CD. Together, these results suggest that Purkinje cell somas integrate dendritic input towards multi-trial, aggregative CD and CE error signals.

There is also evidence of multiplexed spatial encoding in Purkinje cell somas compared to their dendrites. Comparing the correlational overlap of spatial maps (**Fig. 2a**, see Methods) between and across the somatic (**Fig 2b&i**) and dendritic (**Fig 2d&j**) populations for each parameter that had at least 1% proportion encoding per map pixel reveals significant differences between somas and dendrites (**Fig 2h**). Overall, the soma-soma correlation matrices (**Fig 2i**) display the most spatial multiplexing of parameters, followed by dendrite-soma (**Fig 2k**), and finally dendrite-dendrite (**Fig. 2j**). This further supports an enhanced, integrative role for Purkinje cell somas in cognitive flexibility.

These correlation matrices also reveal which parameters are most spatially multiplexed in each population. Of particular interest are CD and CE, flexibility parameters that require combining other signals, including Value, RPE, and reward outcome (Reward or No Reward) to impact Licking behavior. If Purkinje cells have role in this integration, then CD and CE representations ought to emerge alongside the variables that need to be combined. Thus, we tested whether CD and CE-encoding by Purkinje cell somas meet this criterion. Based on the somatic spatial correlation matrix (**Fig. 2i**), the CD and Lick maps are the most spatially correlated with other variables, followed by the CE map. This high spatial co-localization of CD and CE signaling with the necessary variables to calculate these quantities, alongside Lick signals that parallel the behavioral output, provides further support for the hypothesis that cerebellar Purkinje cells participate in in value learning including during cognitive flexibility through CD and CE error-aggregation signaling.

Compared to the somatic population, dendritic maps do not display the same level of multimodal spatial representation of CD and CE, or for any variable (**Fig. 2j**). On average, the spatial correlations between dendritic maps were low (**Fig. 2h**) and do not display the same bias towards CD and CE signaling (**Fig. 2j**). In contrast to the dendrite-dendrite maps, the dendrite-soma maps have a higher average colocalization (**Fig. 2h**). Similar to the soma-soma correlations, CD and Lick have the highest average dendrite-soma spatial map correlations with all other parameters (**Fig. 2k**). The emergence of enhanced CD spatial colocalization in the dendrite-soma correlation maps provides additional evidence that a preferential bias towards the reinforcement learning variables, especially the aggregative CD term, emerges specifically at the level of the soma. Taken together, the results of this spatial analysis suggest that Purkinje cell somas play an active role in generating reinforcement learning signals that drive flexible behavior. Somas not only encode all the parameters needed to implement the reinforcement learning model, they also have a bias towards encoding and spatial integration of flexibility-specific signals compared to Purkinje cell dendrites.

### Temporal encoding of flexibility variables across the cerebellar cortex

Testing the hypothesis that cerebellar Purkinje cell activity contains all the information needed to implement and drive flexible behavior, requires understanding not only *if* (**Fig. ED1a**) and *where* (**Fig 2**) but *when* Purkinje cell representations of reinforcement learning parameters occur. Therefore, we determined the time courses of the calcium signals for each trial for Purkinje cell somas based on the GLM parameters they encoded (see Methods). Finding that the activity of Purkinje cell somas encode temporally specific events (Cue, Lick, Reward, No Reward) as expected, for example cue-encoding soma activity occurs early (**Fig. ED2b**) and is followed by lick (**Fig ED2c**) and reward outcome (Reward and No Reward, **Fig. ED2d&e**), we focused on the activity time courses of somas that encode reinforcement learning parameters (CD, CE, RPE, Value).

Comparing the temporal activity profile for CD and CE encoding in Purkinje cell somas on the reversed cues (H→L and L→H, respectively) to the control cues (H→H and L→L) can isolate significant activity changes specific to cognitive flexibility trials. Quantifying activity during cue delivery/trace (0-2.5s), reward consumption (2.5-5s), and late (5-8s) time intervals reveals that CD-encoding somas activate during and after the reward epoch (**Fig. 3a**), while CE-encoding somas start their activity earlier, during the cue (**Fig. 3b**). Supporting this difference, comparing the distributions of maximum amplitude times for CE and CD encoding somas (**Fig. 3c**) shows the maximum amplitude of the CE somas occurs significantly earlier in the trial than CD (**Fig 3d**). This temporal difference is consistent with the differences in error learning between CE and CD. CE comprises learning from rewards, discrete events in time that can directly inform learning. In contrast, CD learning must be inferred from the *lack* of a temporally distinct reward delivery. It follows that it may take more time to confirm the non-occurrence of reward delivery and to learn to reduce anticipatory licking, as is reflected in the later peak time for CD-encoding somas.

**Figure 3:**
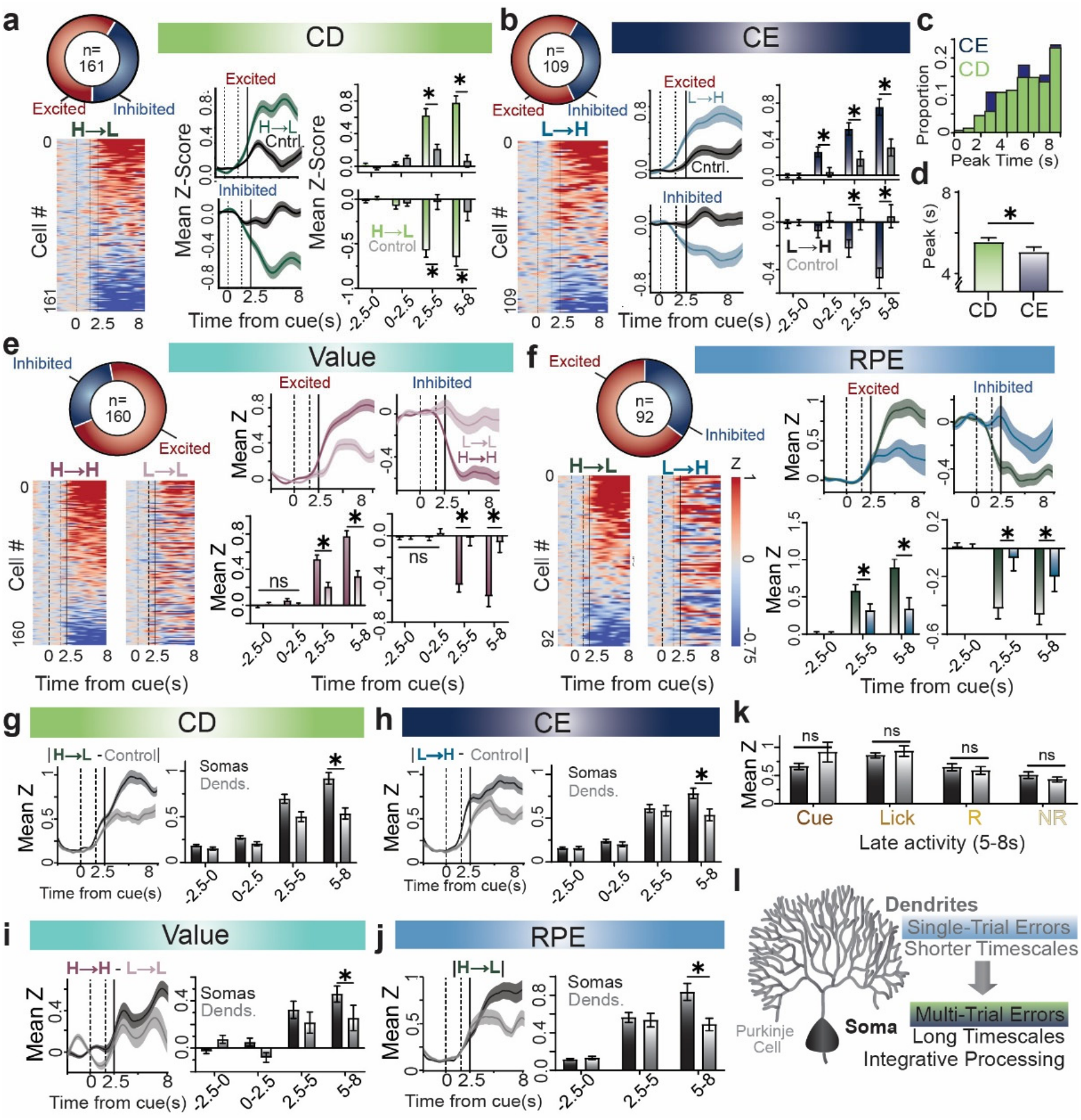
Purkinje cell somas encode reinforcement learning parameters for flexible learning on long timescales. **a**. Identification of CD excited and inhibited cells, with examples. Comparing CD cell activity during the H→L cue compared to control cues (H→H, L→L) identifies periods of CD-specific modulation. This occurs during the reward delivery and late epochs (2.5-5s and 5-8s post cue, respectively, Two-Way ANOVAs, CD vs cntrl. F(1,704)=32.32 (exc), F(1, 544) = 35.08 (inh), both p<0.0001) **b**. CE cells also split into excited and inhibited populations, visible in the population activity. Comparing CE cell activity on L→H and control cues reveals CE modulation occurs during all task epochs (cue (0-2.5s) reward (2.5-5s) and late (5-8s), Two-Way ANOVA, CE vs cntrl. F(1,568) = 28.71 (exc), F(1,288) = 20.41 (inh), both p<0.0001). **c**. Distributions of peak amplitudes between CE and CD cells supports these differences, with CE cells peaking earlier than CD cells on average (**d**) (T-Test CD>CE, t=1.702, df=268, p=0.0449). **e**. Value cells are primarily excited and show differential activity in the reward and late epochs when comparing the stable high (**H→H**) and low (**L→L**) value cues (Two-Way ANOVA H→H vs L→L, F(1,896)=42.79, p<0.0001 (exc) and F(1, 368)=31.25 p<0.0001 (inh). **f**. RPE cells are also primarily excited, which larger magnitude activity for negative reward prediction errors resulting from unexpected reward omissions for the H→L cue, compared to positive reward prediction errors from unexpected reward deliveries on the L→H cue (Two-Way ANOVA H→L vs L→H, F(1,360)=13.86 (exc), p=0.0002, F(1,180)=9.814 (inh), p= 0.0020). **g**. Comparing the difference between H→L and control coding for CD somas and dendrites reveals the late period emphasis is soma specific (Two-Way ANOVA S-D x time F(3,828)=3.564 p=0.0129, late p<0.0001). **h**. Likewise, the difference between L→H and control cues for somas vs dendrites reveals a soma-specific late modulation (Two-Way ANOVA S-D x time, F(3,620)=3.013, p=0.02956, late p<0.0001). **i**. The late coding H→H vs L→L difference in value somas is also significantly enhanced compared to dendrites (Two-Way ANOVA S-D x time, F(3,656)=2.597, p=0.0514, late p=0.0318). **k**. The response magnitude of RPE cells during the H→L late coding period is also enhanced only in somas (Two-Way ANOVA S-D x time, F(2,381)=3.711, p=0.0253, late p=0.0008). **k**. This late activity difference from somas to dendrites is not present in cue, lick, R or NR signaling (Two-Way ANOVA S-D vs parameter F(3,718)=1.097, p=0.3290). For more details, see fig ED3. **l**. Schematic depicting dendrite to soma transformation of errors during reinforcement learning for cognitive flexibility. Abbreviations: S=Soma, D=Dendrite. For all Two-Way ANOVA Bonferroni multiple comparisons, see **Supplementary Table 1**.

Both CD and CE somatic populations displayed strong modulation in the late epoch (5-8s from cue), which occurs largely after licking has ended (see **Fig. 1c&d, ED2c**). To better understand the processes occurring in this time window, we investigated the temporal profiles for somas encoding the other reinforcement learning variables in our model: Value (**Fig. 3e**) and RPE (**Fig 3f**). Both populations have their strongest modulation in the late epoch. Notably, this activity profile is not shared with the representations of the task variables, including Lick, Reward, and No Reward (**Fig. ED2c-e**). This suggests this long timescale activity may be related to cerebellar implementation of reinforcement learning during cognitive flexibility.

The activity profiles for parameter encoding in Purkinje cell dendrites can determine to what degree this preferential late somatic activity is unique. Although dendrites encoding Value (**Fig. ED3g**), RPE (**Fig. ED3h**), CE (**Fig. ED3i**), and CD (**Fig. ED3j**) also display activity in the late period, comparing the time courses between somas and dendrites that encode the same reinforcement learning parameters (**Fig. 3g-j**), reveals soma activity in the late epoch is significantly greater than the dendritic activity. In contrast to the reinforcement learning parameters, there is no difference in late epoch activity between the somas and dendrites for the other model parameters (Cue, Lick, Reward, or No Reward, **Fig. 3k**). This indicates that the enhanced soma activity in the late period is specific to encoding reinforcement learning parameters. Together, the results of this temporal analysis indicate that the cerebellar cortex contributes to reinforcement learning during behavioral flexibility on long timescales—seconds after the observable behavior has ended. The extended temporal contribution is greatest at the level of the soma, further substantiating the hypothesis that Purkinje cell somas actively participate in calculating learning signals to drive flexible behavior (**Fig. 3l**).

### Spatiotemporal modulation of the cerebellar cortex drives flexible behavior

Our results support the hypothesis that Purkinje cells compute reinforcement learning signals for flexible behavior, specifically aggregating meta-RPE signals on long timescales. Spatial encoding analysis indicates a somatic bias towards contingency degradation (CD) signaling in lobule VIa. However, the encoding results are based on generalized linear modeling (GLM) that can only correlatively link neural activity and flexible behavior. Therefore, our final experiment examined for such a causal linkage by testing the hypothesis that activating Purkinje cells in lobule VIa on H→L trials will expedite the contingency degradation-mediated behavioral change of the H→L cue from H to L contingency (**Fig 4a**).

**Figure 4:**
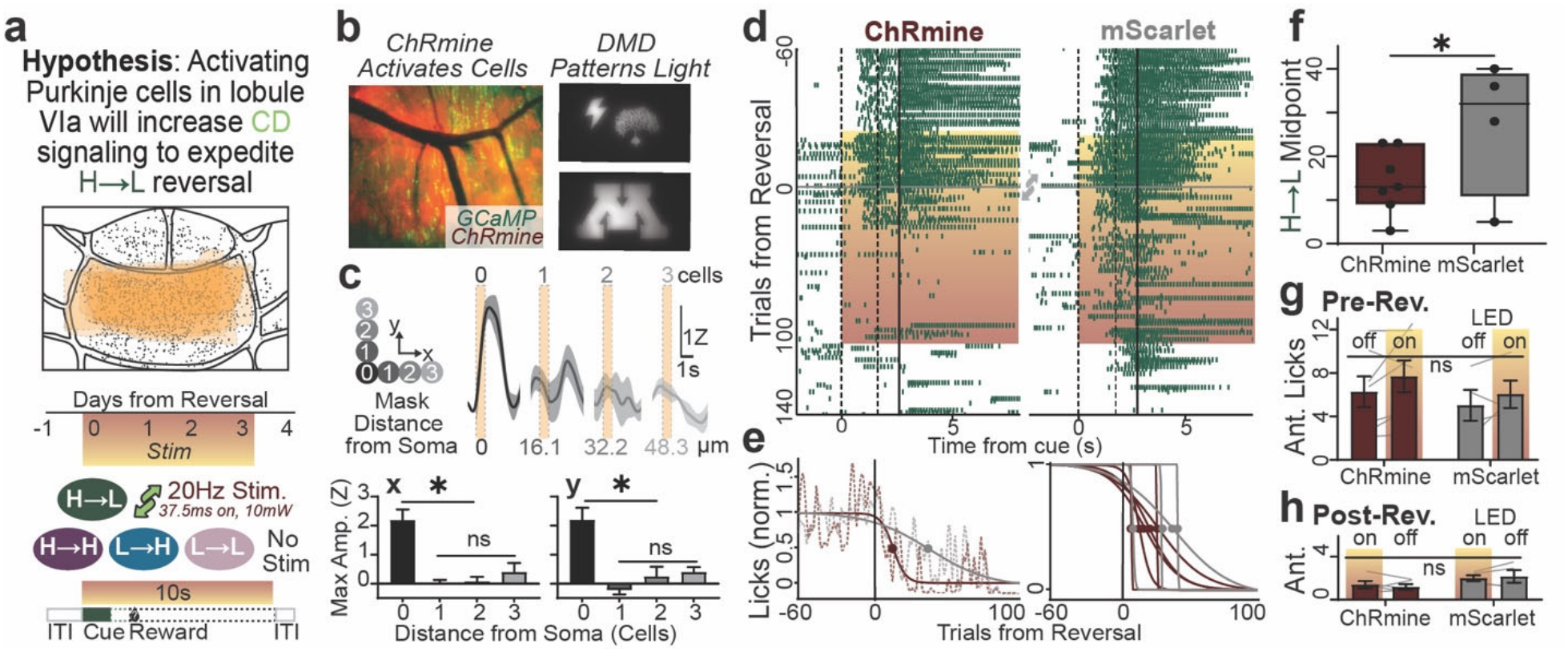
Patterned optogenetic activation of the cerebellum promotes cognitive flexibility behavior. **a.** Experimental hypothesis, with lobule VIa masks, simulation timeline, and parameters. **b.** Expression of the red-shifted channelrhodopsin variant ChRmine facilitates sub-lobular activation when excited by patterned light from a digital micromirror device (DMD). **c.** Although our experiment targets at the sub-lobule level, the resolution of this stimulation is within the diameter of one cell (16.1um). Average traces from cell-targeting stimulation runs, with statistical quantification below. There is significantly more modulation when target ROIs are aligned to somas than offset (RM One-Way ANOVAs, x: F(3,12)=17.95, p<0.0001, y: F(3,12)=20.10, p<0.0001.) **d.** Example lick rasters before, during and after reversal-concurrent stimulation in ChRmine and mScarlet control mice. **e.** Fitting the anticipatory licking data (dashed lines, left) for each mouse with a sigmoid function (solid lines) can quantify the reversal midpoint. **f**. The midpoint of reversal in mice expressing ChRmine and experiencing lob. VIa stimulation is significantly earlier than mScarlet controls, demonstrating expedited contingency degradation (Unpaired t-test ChRmine < mScarlet, t=1.909, df=9, p=0.0443). **g.** There is not a significant difference in licking during stable behavior before reversal with or without stimulation in ChRmine and mScarlet mice (Two-Way ANOVA F(1,18)=0.01702, p=0.8977). **h.** Licking after post-reversal behavior has stabilized also does not significantly differ between light on and off conditions Two-Way ANOVA F(1,14)=0.2437, p=0.6292). For Bonferroni post-hoc correction values, see **Supplementary Table 1**.

Testing this hypothesis requires selectively activating Purkinje cells in lobule VIa. Injecting dio-ChRmine^45,46^ into *pcp2-cre x Ai162*^43,44^ mice conveys the ability to activate and record Purkinje cell dynamics (**Fig. 4b**). Stimulating the ChRmine with patterned light (**Fig. 4b**) from a digital micromirror device (DMD) facilitates spatially specific modulation in lobule VIa (**Fig. 4a**). The validity of this experiment hinges on successfully activating only the target cells and not others in nearby lobules. To establish this criterion, we quantified the maximum amplitude of activation when a soma-sized mask (10-pixel, 16.1 um diameter circle) was centered directly over a Purkinje cell, as well as one, two, and three cell diameters away in both the x and y directions. Significantly elevated activation occurs only when the stimulation mask is centered directly over a cell (**Fig. 4c**), demonstrating that this approach achieves sub-lobular activation of lobule. VIa during flexible behavior.

The spatiotemporal encoding results indicate that lobule VIa participates in contingency degradation signaling during cognitive flexibility for several seconds during the H→L cue. Informed by this and previous work modulating mPFC in this task, targeted stimulation activated lobule VIa for 10s following H→L cue presentation before, during, and after the contingency reversal (**Fig. 4a**). Stimulating 20 trials before reversal and following post-reversal behavior allows quantification of stimulation effects when the behavior is stable compared to its effects on the H→L contingency degradation trajectory. Since the LED stimulation used light in the visual light spectrum (595nm), projecting patterned masks onto lobule VIa in an additional cohort expressing the fluorophore mScarlet without ChRmine controlled for effects attributable to increased visual light during the H→L cue and the possibility of non-ChRmine driven interactions of the LED illumination on the cerebellum.

Example behavioral traces demonstrate an earlier reduction and cessation of anticipatory licking for the H→L cue during lobule VIa stimulation in ChRmine compared to mScarlet mice (**Fig. 4d**). Fitting the number of anticipatory licks with a sigmoid function to identify the H→L reversal midpoint during lobule VIa stimulation (**Fig. 4e**) shows that ChRmine animals reverse significantly earlier than mScarlet mice (**Fig. 4f**). This supports the hypothesis that selectively activating Purkinje cells in lobule VIa casually promotes flexible behavior.

Contingency degradation encoding is not the only enriched population in lobule Via, as there is a notable amount of Lick encoding (**Fig. 2b&c**). As the CD and Lick hotspots overlap in lobule VIa, our stimulation paradigm likely targeted both populations. Comparing lick with stimulation “off” and “on” during stable pre-reversal (the H phase of the H→L) can quantify if stimulation directly impacts licking when contingencies are stable and overall errors are low. There is not a significant difference in LED stimulation “off” (trials −40 to −20) vs “on” licking (trials −20 to −1) in either period in ChRmine or mScarlet animals (**Fig. 4g**). A lack of significant differences in licking when reward contingencies are stable before the reversal implies that the effect of lobule VIa stimulation on the H→L reversal is not likely mediated by a non-specific change in licking across behavioral states.

Our behavior quantification of cognitive flexibility relies on licking—although unlikely, it is possible that the stimulation transiently suppresses licking behaviors during the reversal instead of promoting a learned change in contingency degradation behavior. Comparing the amount of post-reversal anticipatory licking with LED stimulation “on” and “off” can discriminate between the two possibilities. If the stimulation only transiently suppressed the behavior, then the post-reversal stim-off licking should significantly increase, possibly to pre-reversal levels. In contrast, if the stimulation promoted a lasting learned change in contingency degradation behavior, the post-reversal stim-off licking should remain low. In both ChRmine and mScarlet mice, there is not a significant difference in stim “on” and “off” licking post-reversal (**Fig. 4h**). This supports the conclusion that lobule VIa stimulation causally expedites contingency degradation behavior during cognitive flexibility.

## DISCUSSION

Previous behavioral, functional imaging, and lesion studies in humans and animals have implicated the posterior cerebellum in reinforcement learning and flexibility behavior^26–28,35–38^. What this work brings is a mechanistic understanding of how the cerebellar cortex implements flexible behavior. This study tested the hypotheses that the mid-posterior cerebellar cortex represents all the variables needed to implement reinforcement learning to causally impact cognitive flexibility behavior. Towards this end, we simultaneously recorded populations of Purkinje cell somas and dendrites across mid-posterior lobules during an established Pavlovian reversal paradigm. Central to accurately quantifying and modeling flexible behavior, both contingency degradation (CD) and enhancement (CE), are the meta-RPE terms that aggregate individual RPEs over multiple trials. Both Purkinje cell somas and dendrites encode all task (Cue, Lick, Reward, and No Reward) and reinforcement learning variables (Value, RPE, CE, and CD). Compared to dendrites, Purkinje cell somas have greater representations of CE and CD on longer timescales, and these representations are spatially concentrated in lobule VIa and VIb, respectively. Selectively activating Purkinje cells in lobule VIa, the subregion with the strongest CD coding, causally expedites CD behavior. The lack of impact of this stimulation on licking during stable behavior, both before and after the reversal, demonstrates selective cerebellar participation *during* reinforcement learning and cognitive flexibility. Together, these results demonstrate that Purkinje cells in mid-posterior cerebellum encode all necessary reinforcement learning variables to model and implement cognitive flexibility behavior. This understanding lays a foundation to inform future translational efforts to promote flexible behavior via cerebellar modulation.

Owing to the depth of the Z plane in single photon epifluorescence imaging, we are able to simultaneously image Purkinje cell somas and dendrites during cognitive flexibility behavior. Comparing the encoding between dendrites and somas reveals a progression to more integrative flexibility processing. Specifically, dendrites encode greater single-trial RPE information but have less integrated spatial representations and less encoding of aggregative meta-RPE variables than the somas. Strong RPE coding in Purkinje dendrites is consistent with the previous findings during reinforcement learning^47–50^. Extending beyond these studies, Purkinje somas appear to participate in transforming single-trial RPE information into representations of the aggregative, multi-trial meta-RPE signals, CD and CE. Mathematically, computing CD in lobule VIa somas requires RPE, Value, and Reward history input, which are all represented in lobule VIa dendrites, supporting the plausibility of this mechanism. Additional causal effects linking lobule VIa activation and CD behavior further implicate Purkinje cells as active participants in the integrative transformation of error signals to drive cognitive flexibility behavior.

An additional difference between the activity of the Purkinje cell somas and dendrites encoding reinforcement learning variables is that the somatic activity persists longer than the dendritic activity and well beyond the licking behavior. We interpret this prolonged activity as a potential signal to bridge the gap between the temporal occurrence of task events and the time it takes to incorporate new information to enact a change in the behavior. A fundamental aspect of reinforcement learning combines value and associated prediction error information from a trial into an updated estimate for subsequent trials. Eligibility traces are one of the major neural mechanisms thought to bridge information across trials and can be implemented by neural activity that persists for multiple seconds^51–53^. The enhanced somatic representation of reinforcement learning variables and persistent activity of Purkinje cell somas late in the trial is consistent with this concept. Succinctly, learning takes time and the sustained Purkinje cell somatic activity may be one of the mechanisms by which the brain accomplishes this process during cognitive flexibility behavior.

This work provides a quantitative explanation for how cerebellar circuitry contributes to cognitive flexibility behavior. The present findings also help explain why cerebellar damage from lesions and neurodegenerative disease impact cognitive flexibility as the cerebellum contains representations of all key reinforcement learning variables for cognitive flexibility, including specific signals for contingency degradation and enhancement. Since CD coding is concentrated in lobule VIa in the mouse, and activating lobule VIa expedites CD behavior, damage to lobule VIa would likely compromises this crucial cerebellar function and impair cognitive flexibility. These results provide insights at the level of individual neurons and how they work together as populations for how the cerebellum functions beyond its canonical motoric role to generate cognitive flexibility behavior.

## METHODS

All procedures were approved by the University of Minnesota veterinary staff and the University of Minnesota Institutional Animal Care and Use Committee under protocol # 2407A-42180.

### Subjects & Surgery

All recordings took place in male and female *pcp2-cre x Ai162* mice between 3 and 6 months of age bred in house. These mice exhibit sparse expression of GCaMP6s (from the *Ai162*) in Purkinje cells^39,40^ (from the *pcp2-cre*), achieved by crossing separately established and maintained lines for heterozygous pcp2-cre^43^ (B6.Cg-Tg(Pcp2-cre)3555Jdhu/J, JAX #010536) and homozygous Ai162^44^ ([B6.Cg-Igs7tm162.1(tetO-GCaMP6s,CAG-tTA2)Hze/J, JAX # 031562). All mice were housed in a 12-hour reverse light-dark cycle, with experiments conducted during the dark period. Facility and experiment room temperatures were maintained between 68 and 72°F (approximately 20-22.5°C) and at least 30% humidity. In total, cerebellar recordings without optogenetics (**Fig. 1-3**) took place in 13 mice, with 11 additional mice in the CD optogenetics experiment (**Fig. 4**). All animals were group housed before surgery, after which they were singly housed. At least one week before the start of behavior, animals experienced a water restriction of 1-2 mL/day^54,55^ while maintaining at least 85% of their bodyweight. In addition to researchers, facility veterinarians carefully monitored the animals’ condition.

Surgical implantation of transparent polymer windows facilitated recordings of Purkinje cells across multiple cerebellar lobules. Immediately prior to surgery onset, animals received injections of sustained release buprenorphine (Ethiqa HR, 3.25 mg/kg) for pain management and dexamethasone (2mg/kg) to manage inflammation and swelling of the cerebellar cortex. Mice were then anesthetized with 3-5% isoflurane (in 95% O_2_/5% CO_2_), headfixed, and maintained anesthesia at 1.5-2.5% isoflurane. To assess induction and monitor the depth of anesthesia, responses to toe pinch stimuli were assessed every 15 minutes. A rectal probe feedback-controlled head pad maintained animal temperature. Shaving fur on the dorsal surface of the head, scrubbing with 3 alternating passes of povidone-iodine and 75% ethanol, and administering topical lidocaine ensured a clear and sterile incision site with minimal wind-up pain. We then opened an incision and removed fascia to expose the dorsal surface of the skull over the cerebral and cerebellar cortex.

After exposing the skull, the muscle covering the interparietal bone was resected prior to the craniotomy. This resection proved crucial for stability and quality of the posterior edge of the imaging field. Securing the cut muscle with VetBond glue prevented the emergence of spontaneous bleeds. Then, drilling a large craniotomy exposed the cerebellar cortex for imaging. Application of hemostatic sponge helped control any bleeds following the skull removal. For animals from **Fig. 1-3**, we proceeded directly to chamber implant. For optogenetic and control animals in **Fig. 4**, we injected 250 nL of AAV1-EF1a-dio-ChRmine-mScarlet^46^ (A gift from Karl Deisseroth, Addgene 130998) or AAV1-EF1a-dio-mScarlet (A gift from Karl Deisseroth, Addgene 131002) at a depth of 75-150 μm within three sites in lobule VIa: two at the anterolateral corners and one centered along the posterior edge. At least 10 minutes elapsed before the Nanoject injector was removed.

To protect the cortex and facilitate longitudinal imaging, we implanted an engineered transparent polymer skull that conforms to the contours of the skull margin and exposed cerebellar cortex. For best stability and imaging field quality, the implant should sit completely on the brain and not on top of the edges of the skull margin. After an initial thin layer of Loctite superglue to secure the window to the skull, a Metabond layer fully secured the window in place alongside a titanium head-fixation bar. This implant, engineering files, and additional details on this procedure are available in Streng et al. 2025 (PMID: 40555517). In a departure from the Streng procedure^40^, we fabricated the window from Phrozen RPG resin printed on a Phrozen 8k mini printer. The additional flexibility from this material improved our ability to conform the polymer window to the cerebellar cortex and increased the stability and quality of the imaging field. Following implant, we once again applied topical lidocaine, remove the animal from anesthesia, and allowed it to recover on a heating pad. Mice were monitored for at least three days following surgery. All mice recovered for at least one week before undergoing water restriction and subsequent experiments.

### Cognitive Flexibility Task

We employed a Pavlovian reversal learning task to capture cognitive flexibility behavior, noting that the cerebellum plays critical roles in Pavlovian and classical conditioning behaviors^50,56–58^. Habituation sessions acclimated mice to headfixation building up to the length of the full task, from 15 to 30 to 55 minutes with random uncued deliveries of 2.5 5 µL 10% sucrose through a metal spout. The headfixation apparatus contains two ear bars that connect to tabs on the cranial implant via screws and contains a custom printed chair for mice to sit in lined with aluminum tape. After these three habituation sessions, mice begun task training. Mice reliably learn this task^19^, based on random 1.5s delivery of four odors with neutral valence^59,60^ that signal high (85%, H) or low (15%, L) probability delivery of a 2.5 µL 10% sucrose reward following a 1s trace interval. These odors included geraniol (floral), limonene (lime), benzaldehyde (almond), ethyl butyrate (pineapple), pinene (pine), cis-3-hexenyl acetate (apple), and butanol (banana) diluted to 10% in mineral oil, counterbalanced across mice^19,61^ and delivered via a custom olfactometer at constant air flow (2 psi), so the presence or absence of airflow could not act as a surrogate cue. After the initial acquisition, mice experienced a single contingency reversal, where one cue underwent contingency degradation (CD) from high to low reward probability (H→L), and simultaneously another cue underwent contingency enhancement (CE) from low to high probability (L→H). Two unreversed cues (H→H, L→L) served as internal controls. Anticipatory licking between cue and reward quantified animal performance and adaptation to the new contingencies^41,42^. The contingencies changes were not pre-indicated to the animals, so anticipatory licking towards reversed cues takes time to change but eventually re-stabilized. Together, the changes to learned contingencies comprise cognitive flexibility. Because of the control cues that do not reverse, this task allows selective dissociation of CD (H→L) and CE(L→H) elements of flexibility. All behavior hardware was custom built and Arduino Mega controlled^61^, with animal performance saved though serial communication and custom Python scrips, similar to other systems^54,62^

### Cognitive Flexibility Model (meta-RPE)

A central goal of this work was to quantify cognitive flexibility encoding in Purkinje cells across the cerebellar cortex. The meta-RPE computational flexibility model established previously (Hjort et al. 2026, PMID 42092148) quantifies how much cognitive flexibility occurs on each trial^19^. In alignment with established protocols^19,51,63–66^, an animal’s choices (defined as the presence or absence of anticipatory licking above baseline, **Fig. 1c**) are fit to each of the four reversal cues to produce a value (Q) function for each cue across reversal (**Fig. 1f**). For every trial of a given cue type, the model returns an estimated value for the next trial (Q_t+1_) by comparing how the outcome (r_t_) differs from the prediction (Q_t_), collectively known as the reward prediction error (RPE, *δ*_t_). Additional terms reflect the accumulation of RPEs across trials that are either repeatedly positive (contingency enhancement, abbreviated CE, which occurs on L→H trials and averages at rate *e*) or negative (contingency degradation, abbreviated CD, associated with H→L trials and averages at rate *d*) for a given cue type over time. Together the CD and CE terms comprise meta-RPE, modulate learning rate, and represent a quantitative cognitive flexibility signal (**Fig. 1f**). This model outperforms other learning models that do not include error accumulation terms during cognitive flexibility behavior^19^. The meta-RPE model accounts for individual differences in animals, since each animal’s choices and Value estimates are fit to their unique cue-reward history and anticipatory licking behavior. The model outputs Value, RPE, CE, and CD (**Fig. 1f**) that serve as parameters that could predict neural activity, tested with generalized linear encoding models.

### Recording the Cerebellar Cortex

We recorded neural ensemble activity concurrently as mice performed the task using a single-photon epifluorescence microscope (Thorlabs Cerna). Acquiring data from half the cerebellar cortex at 4x zoom (Nikon AZ plan Apo 4x), 7.5Hz and 1024×1024 μm resolution with an Andor Zyla 2.5 camera balanced the requisite pixels per cell for quality extraction of single-cell calcium transients and data size for storage. Recording from the left (7 mice) and right (6 mice) cerebellar cortex was balanced across animals. As there were no notable differences between the hemispheres, we collapsed them across midline to generate a single map from all animals. Leveling the window (Thorlabs TTR001) relative to the microscope each day maximized the focus quality of each recording. Illuminating the plane with pulses of 470nm light (Cairn OptoLED) recorded calcium-dependent fluorescence. We accounted for signal contamination from calcium-independent fluorescence and out of plane signal computationally using neuropil correction later in the pipeline (see below). Concurrently with the mesoscale imaging, important behavior events (cue delivery, licks, rewards or omissions, and every triggered microscope frame) were recorded using custom Arduino hardware and an infrared behavior camera (FLIR blackfly 3.0). After the session, these three data streams were integrated into a single time structure for subsequent analysis. Ensuring daily power output measurements were under 20 mW supported longitudinal imaging by minimizing brain heating and photobleaching. We recorded daily across stable pre-reversal, reversal, and post-reversal behavioral timepoints, a total of 4-6 days. When mice were not actively in the recording chair, we covered the chamber with a custom fit, protective PLA cap that protects the window from debris accumulation, scratching, and direct impact to the brain.

### Somatic and Dendritic Signal Extraction

The sparse GCaMP expression strategy permitted visualization of individual somas (n=13/13 mice) and dendrites (n=12/13 mice) in the same animals within the recorded field of view (**Fig. 1j**). To extract these signals, suite2p first performed rigid motion correction following largely the default settings. However, somatic signal extraction did require changes from a standard suite2p pipeline. Instead of using the functional detection module, the anatomical detection module on suite2p’s generated enhanced mean image, with seed diameter 6 pixels (∼10um) and the “nuclei” pretrained model isolated hundreds of somas in each animal for subsequent analysis. To account for contamination of background fluorescence in each somatic signal, suite2p also computed neuropil fluorescence in a donut shape around each soma with a minimum total radius of 20 pixels and total area of 200 pixels. In total, the somatic dataset consists of 3203 somas from 13 mice (**Fig. 1k**).

The built-in “dendrites/axons” example ops file in suite2p performed poorly on extracting Purkinje cell dendrites, so we extracted dendritic ROIs using intersectional criteria. The first was morphological, manually identifying and drawing thin, elliptical structures that were oriented approximately parasagittal to the folium from median intensity projection images. These outlines are visually similar to those reported in two-photon (2P) studies^47,48^. To directly compare 1P vs 2P spatial footprints, we recorded Z-projection stacks (on a LeicaStellarisDIVE with a MaiTai DeepSee Sapphire laser tuned to 920nm) in a subset of mice to measure the length and maximum width of dendrites within the same animals between the two modalities. In a two-way ANOVA of this analysis (A=1P vs 2P, B=dendrite length vs width, A-B F(1,1418)=85.92, p<0.0001, Bonferroni post-hoc), 1P dendrites are not significantly wider (1P: 17.58+/-5.82 μm, n= 564 dendrites from 3 animals, 2P: 15.43+/-6.36 μm, n= 147 dendrites from the same n=3 animals, p=0.7907) than in 2p recordings but are slightly shorter (1P: 113.3+/-39.22 μm, 2P: 144.3+/-33.71 μm, p<0.0001). Given that we performed 2p analysis throughout the full z-volume, shorter dendrites from a single 1P plane would be expected.

Our second criterion was functional using spatial independent component analysis (sICA) which we have shown can identify dendritic-like structures^40^. For the sICA, optical recordings were filtered by a 3D gaussian filer and then tiled in 16 segments (256×256 pixels). Each segment was processed independently to extract 60 independent components. The ICs were area thresholded (>400 contiguous pixels) and inspected to eliminate vasculature and noise artifacts. From the candidate sICA ROI set for each mouse, we first masked out somatic footprints (from Suite2p) and then overlaid the dendritic footprints from FIJI. Only pixels present in both the structural and functional segmented dendritic images defined a dendritic ROI, thereby meeting both the structural and functional criteria. In total, the dendritic dataset contains 1242 dendrites from 12 mice. We excluded one mouse from the dendrite analyses as it had few dendrites from the morphological criterion, and none passed the sICA functional criteria. Like the somas, the dendritic ROIs also underwent neuropil correction (a 10-pixel donut surrounding each ROI) to account for contaminant background fluorescence. After isolation, somatic and dendritic ROIs then underwent further analysis to link their activity to task and reinforcement learning parameters.

### Flexibility Encoding Analysis via Generalized Linear Modeling (GLM)

This study needed to dissociate the tight temporal co-occurrence of reinforcement learning variables and sensorimotor responses. For example, during the cue period the cue odor itself, the Value of the cue-reward association, and the anticipatory Licking motor response co-occur. Performing leave-one-out GLM largely mitigates this issue^19,61,67^, as this approach accounts for all other quantified variables when attributing significant encoding of any particular parameter. In order to dissociate task and reinforcement learning variables, both are included in the full model. The task parameters of interest include Cue (delivery and trace interval), Lick (shifted 300ms back and forward relative to the true lick occurrence in time to account for preparatory and feedback activity), Reward delivery (R), and No Reward (omission, abbreviated NR). The reinforcement learning parameters came from the meta-RPE^19^ cognitive flexibility model—Value RPE, CE, and CD. Fitting each animal’s data individually customizes the model fit to each animal’s specific learning parameters, trial order, and neural activity.

Following established methods to attribute significant encoding of a given parameter for a soma or dendrite, we first fit a model that includes all predictors together. This acts as a benchmark for subsequent analysis. The statistical GLM package with sample calcium data from previous work is available at https://github.com/stuberlab/Hjort-et-al.-2026-PFC-and-reversal-Learning. Our overall goal of the GLM was not only to generate a fit score for all parameters together, but to understand which specific parameters were encoded in a given cell. To determine the contribution of a given variable, we fit another model with just that variable removed while all others remain. If the leave-one-out model displays a statistically worse prediction of that cell’s activity than the full model, then the cell encodes that variable^19,61,67^. The significance of the encoding is determined by comparing the actual data to a null distribution of randomly time-shifted neural activity that preserves the overall structure of the calcium data, since the shape of GCaMP transients is not independent from timepoint to timepoint^19^. Using this method, if two predictors are interchangeable in predicting neural activity, the leave-one-out model R^2^ will not decrease, and significant encoding will not be attributable to either parameter if the resulting p-value is greater than the α=0.05 significance threshold. Thus, this method only assigns significant encoding to a parameter that makes a statistically significant contribution to the cell’s activity independent of the other model parameters. Comparing overall encoding percentages from somatic and dendritic ROIs can then reveal which compartments display preferential encoding for certain parameters of interest (**Fig. 2f&g**).

### Spatial Map Construction and Analysis

The next step was to take the GLM extracted set of parameters encoded for the somas and dendrites and determine their locations within the cerebellar cortex. This analysis occurred at two scales: within the lobules of individual mice and aligned to an aggregate map. For the lobule level analysis for individual mice, we generated a map for each model parameter and placed all soma ROIs with significant GLM encoding (GLM+) on each lobule imaged (V, VIa, VIb, simplex, and/or Crus I) with black indicating encoding for each specific parameter and gray indicating significant encoding of another parameter. This analysis not only provides the location of each identified soma with GLM+ encoding but also reveals differential spatial encoding of both task and reinforcement learning parameters (**Fig. ED1b**). Similar individual maps were generated for the dendritic ROIs (not shown).

To better understand the overall spatial distribution of task and reinforcement learning parameters in the mid-posterior cerebellum, we generated an aggregate map across all mice by registering the FOV for each mouse to an established vascular map^68^ based on the similarities in its vasculature to the target map (**Fig. 2a**). In all cases, at least two major vessels could be aligned, supporting accuracy of this method. To construct an aggregate map for encoding of each variable, we then aligned the encoding maps from individual mice (**Fig. ED1b**) to the shared vasculature registration (**Fig. ED2a&f**).

Next, we determined the relative parameter density across these maps by computed the regional encoding percentage of a given variable (GLM+ cells for that variable vs others) using a 30-pixel sliding window and applying a gaussian filter with the same radius on the resulting image. This generated density maps (**Fig. 2b**) that show which cerebellar lobules are enriched for each parameter of interest. The density-based approach accounts for non-uniform sampling of cells within the field of view so that the encoding maps are not inherently biased towards highly sampled regions. Supporting the validity of this aggregate registration, hotspots in lobule VIa for CD and lobule VIb for Value (**Fig. 2b**) are also present in the mouse-specific lobule approach (**Fig. 2c & ED1a&b**). This indicates an encoding result from one mouse likely does not overly bias the shared spatial map. Bolstering both registration approaches, there was a high degree of agreement in lobule assignment between the two methods (Mean +/- SEM overlap=85.6 +/- 1.98% from n=46 lobular comparisons across n=13 mice, One-Way Repeated Measures Mixed Effects Analysis revealed no significant difference between lobules as F(4,38)=1.116, p=0.3635). Repeating the aggregate map analysis for the isolated dendritic ROIs generated dendritic encoding maps that could be compared to somatic coding maps (**Fig. 2d**).

Computing the overall correlation (**Fig. 2h**) between somatic (**Fig. 2i**), dendritic (**Fig. 2j**), or dendrite-soma (**Fig 2k**) spatial maps reveals the degree of spatial multiplexing, or overlap, between variable maps. Restricting the analysis to pixels with at least 1% encoding sidestepped artificially high correlations from pixels with very low overall representations (i.e. maps with near zero coding in the same place). The average correlation between one parameter and all others (excluding its own autocorrelation) was computed and statistically compared to the average spatial co-localization with every other parameter (**Fig. 2i-k**). Together, the spatial registration and correlation analyses determined where cognitive flexibility parameters were enriched and co-localized within the cerebellar cortex.

### Temporal Analysis of Parameter-Encoding Cells

While the spatial analysis identified where CD and CE encoding cells were concentrated, we also analyzed the temporal activation profile of flexibility and reinforcement learning coding somas and dendrites during the reversal phase of the cognitive flexibility task. For all comparisons, we first created a peri-stimulus time histogram for each cell on each of the four cues (H→L, H→H, L→H, L→L). Differential activity for each parameter can be isolated through by comparing the activity among the four cues. For CD- (**Fig. 3a**) and CE-encoding (**Fig. 3b**) populations of somas and dendrites, we compared their activity on the relevant reversed cue (H→L for CD and L→H for CE) to their average on the control cues (H→H and L→L). Since reversal is a dynamic process, including both H→H and L→L control cues can account for when a given reversed cue is H, L, or in between. For Value-encoding somas and dendrites we compared activity on stable high (H→H) and low (L→L) value cues (**Fig. 3e**). RPE encoding involved comparing the activity for the H→L and L→H cues (**Fig. 3f**), based on primarily negative reward prediction errors from omissions and positive reward predictions from unexpected reward deliveries, respectively. For all comparisons, we statistically compared activity in four epochs: pre-cue (−2.5-0s), during the cue/trace interval (0-2.5s from cue onset), during reward delivery and consumption (2.5-5s from cue onset) and a “late” period (5-8s). From this analysis, we noted that CE cells might activate earlier on their respective cues than CD cells. Comparing the time of maximum amplitude (**Fig. 3c**) for each somatic encoding profile further tested this relationship (**Fig. 3d**).

Performing the same analysis of the temporal activity for dendrites encoding Value (**Fig. ED3g**), RPE (**Fig. ED3h**), CE (**Fig. ED3i**), and CD (**Fig. ED3j**) allowed for a comparison of the any differences in temporal profiles between somatic and dendritic ROIs (the difference between the two temporal traces in **Fig. 3a&b, 3e&f & ED3g-j**). Quantifying the activity between somas and dendrites in four epochs: pre-cue (−2.5-0s), cue (0-2.5s), reward (2.5-5s), and late (5-8s) revealed a preferential enhancement in late activity within the somatic population encoding reinforcement learning parameters (**Fig. 3g-j**). To determine if this was specific to reinforcement learning parameters, we performed the same late comparison on somas (full traces in **Fig. ED2b-e**) and dendrites (full traces **Fig. ED3b-e**) encoding task parameters Cue, Lick, Reward, and No Reward. None of these displayed the same late increase in somatic activity (**Fig. 3k**).

### Spatially Patterned Optogenetics & Behavior

To casually link long-timescale CD-encoding activity in lobule VIa to contingency degradation behavior during cognitive flexibility (**Fig. 4a**), we performed spatially patterned optogenetics using a digital micromirror device (DMD, Mightex Polygon) directing light from a 595 nM high powered LED (Thorlabs SOLIS-595C) to activate the red-shifted channelrhodopsin derivative ChRmine^45,46^ (**Fig. 4b**). Ensuring the power output through the objective each day is less than 10mW ensures safe photoactivation of ChRmine without photobleaching or damage to the mice. First, we tested the spatial resolution of this approach^69^, aligning a soma-diameter (16.1um) mask directly over an individual cell as well as one, two, and three diameters away. After motion and neuropil-correcting the data, we isolated time windows with sweeps of this resolution analysis in the x and y direction. Visualizing the average peak trace of all cells targeted (n=5 cell sessions from n=2 animals) shows that significant activation only occurred when the mask was directly centered over the cell of interest. Quantifying this in a 2s window following each targeted stimulation supported the conclusion that significant stim-locked modulation of each cell only occurs when it is directly targeted (**Fig. 4c**).

The main goal of this experiment was to activate lobule VIa during the reversal phase of the task and test whether this expedited the CD-mediated H→L reversal. Accordingly, custom Arduino scripts delivered DMD-patterned light at 20Hz, 37.5ms, for 10s following H→L cue presentation^19^ directly to masks tailored to the shape of lobule VIa in each animal as they underwent the reversal. **Fig 4a** shows the span of these masks, as well as all the cells visualized with sparse GCaMP expression. Animals received stimulation on 3 total days: the day containing stable behavior plus the H→L and L→H reversal, as well as 2 additional days on the reversed contingency. Their behavior continued one additional day to assess post-reversal laser-off behavior. We concurrently collected images from a camera aimed at the animal’s body and did not observe major off-target motor effects of the stimulation.

Fitting anticipatory licking behavior (**Fig. 4d**) with sigmoid functions (**Fig. 4e**) described sustained changes in licking behavior, in alignment with established protocols for this task^19^. The sigmoid “midpoint” is the inflection point of the curve, when the behavior is changing the most and the H→L transformation is halfway through. Comparing this midpoint value between ChRmine and mScarlet control animals provided a quantitative measure of reversal progress, implicating the stimulation in causal behavioral change (**Fig. 4f**). To further quantify potential licking confounds, we calculated the average number of anticipatory licks when behavior was stable before (trials −40 to −20 of the H→L cue as pre-off and −20 to −1 as pre-on) and after (trials 80 to 100 as post-on and 100 to 120 as post-off) the reversal. Two CD ChRmine mice from a pilot cohort did not experience the post-reversal laser off timepoint, and so their behavioral data is not included in **Fig. 4g&h**. Observing no significant licking effects before or after reversal contributed to the conclusion that simulating lobule VIa causally expedites CD behavior.

### Shared Statistical Testing

All statistical hypothesis testing occurred in GraphPad Prism 11, except for the GLM, as described above. The GLM package was previously released for public access at https://github.com/stuberlab/Hjort-et-al.-2026-PFC-and-reversal-Learning. We set a=0.05 as our threshold for significance in all comparisons. We accounted for repeated measures when applicable and performed Bonferroni multiple comparisons corrections on all ANOVA tests. We will release all data necessary to produce the statistical conclusions from figure panels with the final version of the manuscript. Data pre-processing took place using custom Python 3.7 scripts. All these Jupyter Notebooks and other datasets are available at reasonable request.

## ACKNOWLEDGEMENTS

We thank A. Theis for histology assistance, and R. Carter for maintaining the microscope. We also thank K. Deisseroth for the gift of ChRmine and mScarlet constructs available via Addgene. This work was supported by the University of Minnesota’s Neuroimaging Postdoctoral Fellowship Program, College of Science and Engineering’s, and the Medical School’s NIH funded T32 Neuroimaging Training Grant T32EB031512 (MMH) alongside a MnDrive Postdoctoral Fellowship (MMH), P30DA048742 (TJE) and R21NS14315 (TJE).

## AUTHOR CONTRIBUTIONS

*Conceptualization & Methodology*: MMH and TJE. *Investigation*: MMH, SMM, KNL. *Data Curation:* MMH and LSP*. Visualization & Formal Analysis*: MMH. *Resources*: TJE. *Writing - Original Draft*: MMH. *Writing - Review and Editing*: MMH and TJE with input from all authors. *Supervision*: TJE. *Funding Acquisition*: MMH, TJE.

## ADDITIONAL INFORMATION

Supplementary Information is available for this paper. All data available upon reasonable request. Other correspondence and requests for materials should be addressed to the authors.

---

**Extended Data Figure 1:**
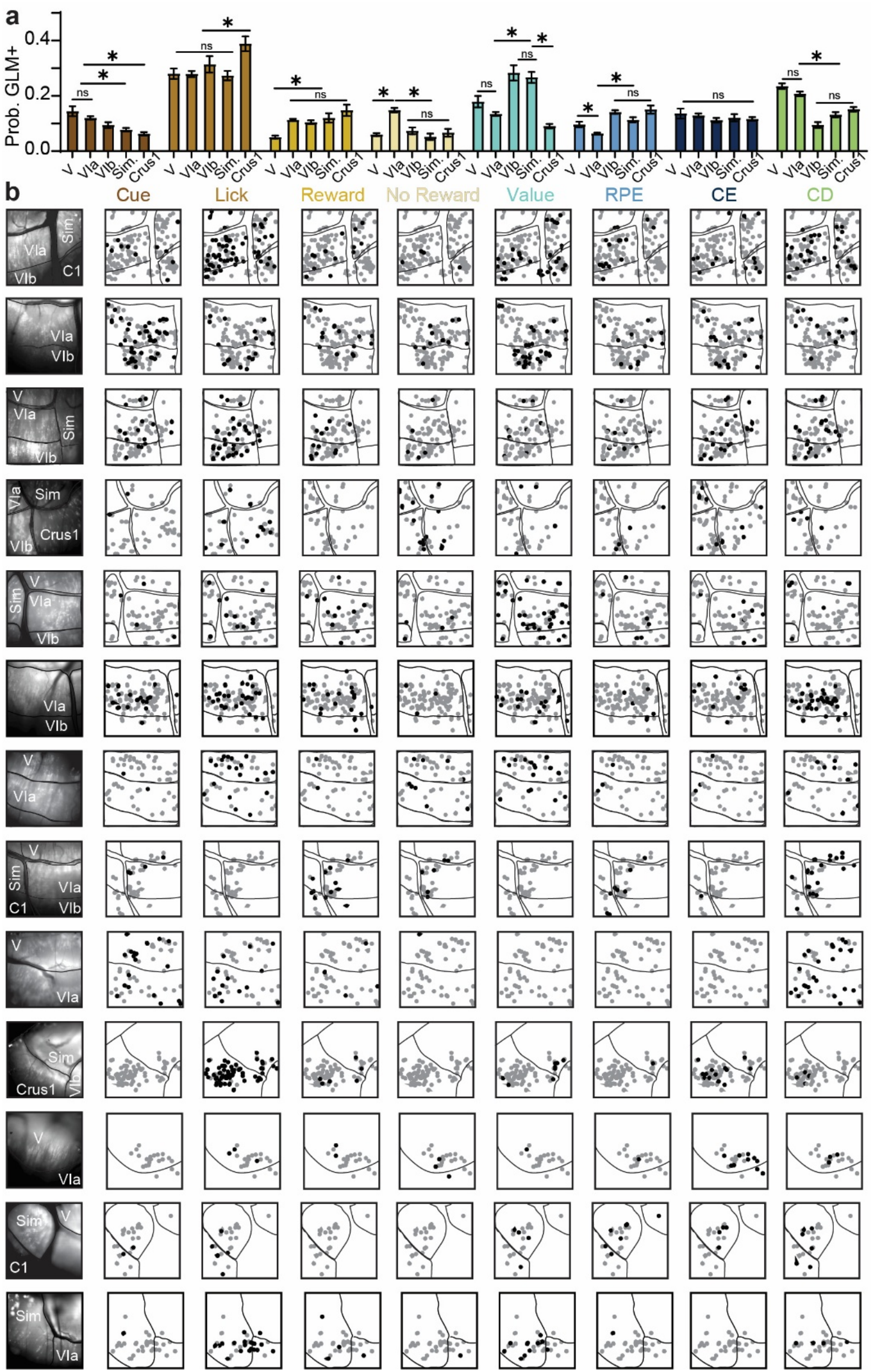
Animal specific lobule analysis of cerebellar coding during flexibility. **a**. Lobule analysis detailing density of parameter encoding across cerebellar subregions (Two-Way ANOVA, region x variable F(28,6880)=16.04, p<0.0001). **b**. Regional encoding for each animal x variable, with marked lobule boundaries. All cells have an additional 2 pt. outline for visualization. These outlines were not used for any quantitative analysis.

**Extended Data Figure 2:**
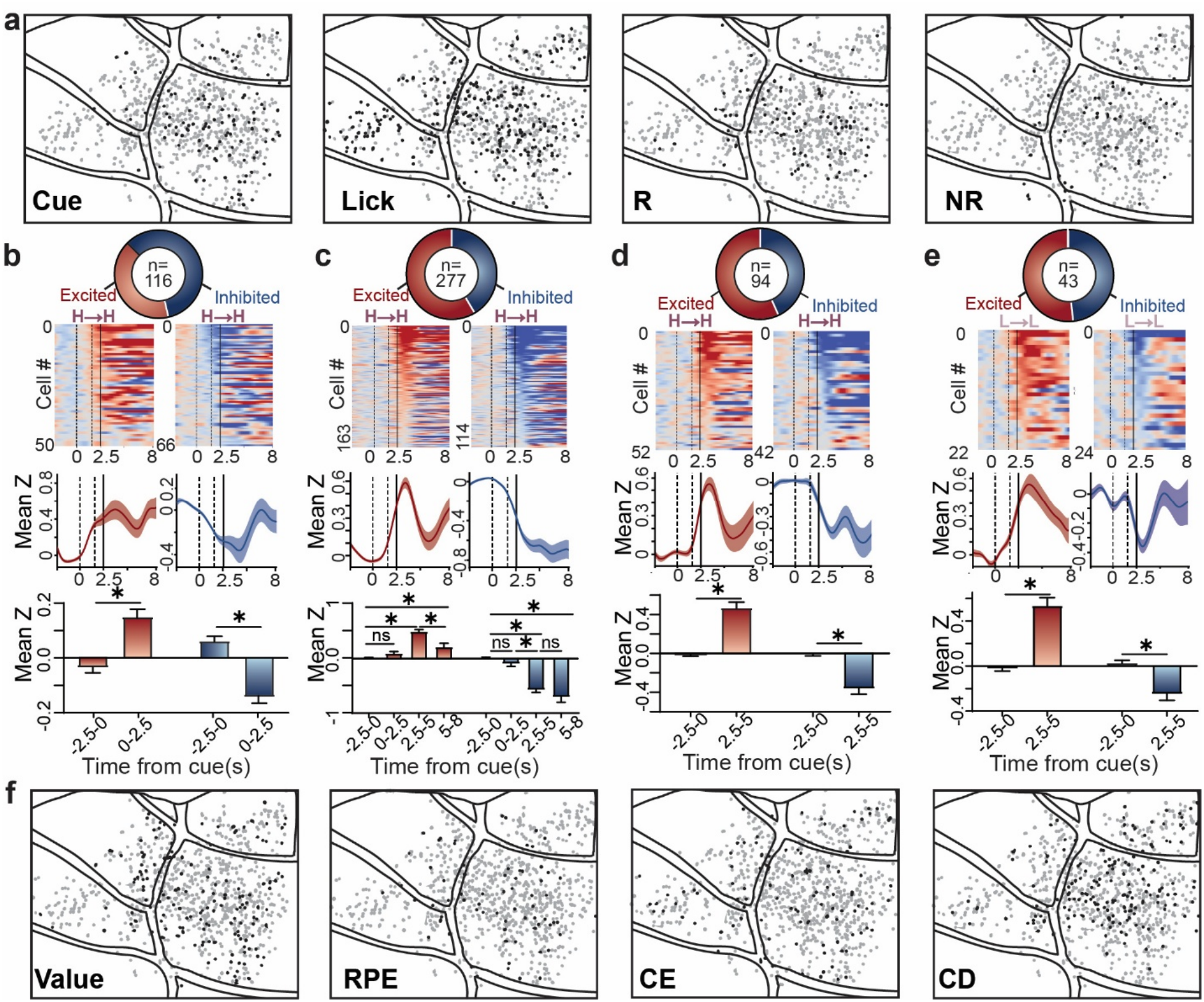
Soma registration for regional encoding maps. **a.** Registered maps depicting the location of cells encoding (black) Cue, Lick, R and NR alongside all other GLM+ cells (gray). Cells have a 1 pt. outline to aid visualization in this figure. Outlines were not used for any quantitative analysis, including the spatial filtering of these maps that generated Fig. 2b. **b**. Validation of cue cell activity-there is a significant difference between baseline and cue activity of cue encoding cells (Two-Way ANOVA cue +/- x time, F(1,228)=67.86, p<0.0001). **c**. Lick cells are primarily excited, and modulated during the reward period (2.5-8s), when licking is highest (Two-Way ANOVA lick x time epoch, F(3, 1110)=48.10, p<0.0001). **d**. As expected, reward cells are significantly modulated during reward delivery (Two-Way ANOVA reward vs baseline, F(1,184)=73.55, p<0.0001), as (**e**) are NR cells (Two-Way ANOVA NR vs baseline, F(1,88)=59.57, p<0.0001). **f**. Registered maps depicting the location of cells encoding (black) Value, RPE, CE, and CD alongside all other GLM+ cells (gray). Spatial filtering of these maps without outlines created Fig. 2b. The activity of these cells is available in Fig. 3 ***a-b, e-f***. For all Two-Way ANOVA Bonferroni multiple comparisons, see **Supplemental Table 1**.

**Extended Data Figure 3:**
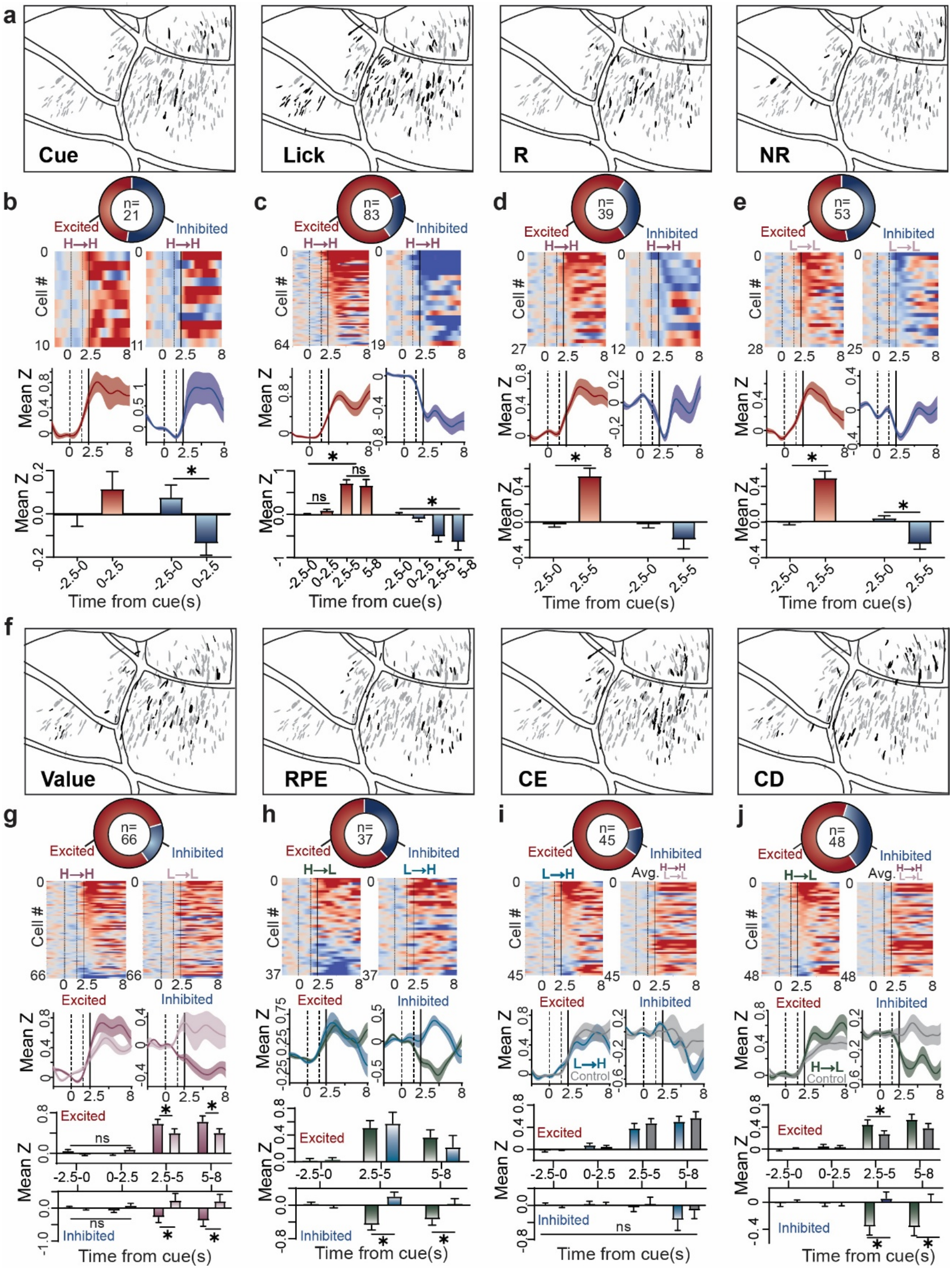
Dendrite registration maps and activity. **a.** Registered maps depicting the location of dendrites encoding (black) Cue, Lick, R and NR alongside all other GLM+ dendrites (gray). All dendrite ROIs have a 1 pt. outline to aid visualization in this figure. Outlines were not used for any quantitative analysis including the spatial filtering of these maps that produced Fig. 2d. **b.** Cue dendrites are modulated during the cue period (Two-Way ANOVA, F(1,38)=6.695, p=0.0136). **c**. Lick dendrites are active during reward delivery, when licking is highest (Two-Way ANOVA, F(3,324)=15.01, p<0.0001). **d**. Reward coding dendrites are significantly modulated during H-H trials which are primarily reward delivery (Two-Way ANOVA, F(1,74)=18.26, p<0.0001). **e**. No Reward encoding dendrites display strong modulation during L-L trials which are primarily reward omission (Two-Way ANOVA, F(1,102)=48.88, p<0.0001). **f**. Registered maps depicting the location of dendrites encoding (black) value, RPE, CE and CD alongside all other GLM+ dendrites (gray). Spatial filtering of these maps without outlines generated Fig. 2d. **g.** Value encoding dendrites display modulation differences for the high and low value cues, but do not display differences between reward and late epochs (Two-Way ANOVA, F(3,416)=34.97(exc), p<0.0001, F(1,96)=10.04 (inh), p=0.002). **h.** RPE encoding dendrites display some differential activity for H→L and L→H trials, but do not display differences in the reward and late epochs (Two-Way ANOVA, F(2,132)=9.856 (exh), p=0.0001, F(2, 78)=6.449 (inh), p=0.0026). **i**. CE coding dendrites exhibit limited differences between the L→H and control cues (Two-way ANOVA, F(3,304)=0.8120 (exc), p=0.8120). F(3,40)=0.3558 (inh) p=0.7852) **j.** CD enoding dendrites also display some differences to control cues (F(3,240)=1.241 (exc), p<=0.2954, late p=0.0668, F(3,128)=3.324 (inh), p=0.0219, late p=0.0030).

