## Supplemental Table 1 for "A Spatiotemporal Code for Cognitive Flexibility in the Mid-Posterior Cerebellar Cortex"

### SUPPLEMENTARY TABLE 1: STATISTICAL RESULTS FOR ALL FIGURES

| Figure | Test | Result | |
|---|---|---|---|
| 1e | <u>Repeated Measures Two-Way ANOVA</u><br>Factor A: Anticipatory Licks to Cue Type<br>Factor B: Pre vs Post Reversal<br>*Bonferroni Correction for Multiple Comparisons*<br>n=13 animals | **A: F(3,96)=37.19** | **p<0.0001** |
| | | B: F(1,96)=2.185 x$10^{-5}$ | p=0.9962 |
| | | **A-B: F(3,96)=21.34** | **p<0.0001** |
| | | **H→L:Pre vs. H→L:post** | **p<0.0001** |
| | | H→L:Pre vs. H→H:Pre | p>0.9999 |
| | | H→H:Pre vs. H→H:post | p=0.6541 |
| | | **L→H:Pre vs. L→H:post** | **p<0.0001** |
| | | L→H:post vs. H→H:post | p=0.2244 |
| | | **H→L:post vs. H→H:post** | **p<0.0001** |
| | | **L→H:post vs. L→L:post** | **p<0.0001** |
| 2c | <u>Two-Way ANOVA</u><br>Factor A: Lobule<br>Factor B: Parameter Encoding<br>*Bonferroni Correction for Multiple Comparisons*<br>n=13 animals, n=412 cells VIa, 134 cells VIb<br>*With ED1b, see below for additional comparisons* | A: F(4,6880)=0.3486 | p=0.8451 |
| | | **B: F(7,6880)=147.3** | **p<0.0001** |
| | | **A-B: F(286880)=21.34** | **p<0.0001** |
| | | VIa | |
| | | **Cue vs. Lick** | **p<0.0001** |
| | | Cue vs. R | p>0.9999 |
| | | Cue vs. NR | p=0.2398 |
| | | Cue vs. Value | p>0.9999 |
| | | **Cue vs. RPE** | **p<0.0001** |
| | | Cue vs. CE | p>0.9999 |
| | | **Cue vs. CD** | **p<0.0001** |
| | | **Lick vs. R** | **p<0.0001** |
| | | **Lick vs. NR** | **p<0.0001** |
| | | **Lick vs. Value** | **p<0.0001** |
| | | **Lick vs. RPE** | **p<0.0001** |
| | | **Lick vs. CE** | **p<0.0001** |
| | | **Lick vs. CD** | **p<0.0001** |
| | | **R vs. NR** | **p=0.0285** |
| | | R vs. Value | p>0.9999 |
| | | **R vs. RPE** | **p<0.0001** |
| | | R vs. CE | p>0.9999 |
| | | **R vs. CD** | **p<0.0001** |
| | | NR vs. Value | p>0.9999 |
| | | **NR vs. RPE** | **p<0.0001** |
| | | NR vs. CE | p>0.9999 |
| | | **NR vs. CD** | **p<0.0001** |
| | | **Value vs. RPE** | **p<0.0001** |
| | | Value vs. CE | p>0.9999 |
| | | Value vs. CD | p<0.0001 |
| | | **RPE vs. CE** | **p<0.0001** |
| | | **RPE vs. CD** | **p<0.0001** |
| | | **CE vs. CD** | **p<0.0001** |
| | | VIb | |
| | | **Cue vs. Lick** | **p<0.0001** |
| | | Cue vs. R | p>0.9999 |
| | | Cue vs. NR | p>0.9999 |
| | | **Cue vs. Value** | **p<0.0001** |
| | | Cue vs. RPE | p=0.3623 |
| | | Cue vs. CE | p>0.9999 |
| | | Cue vs. CD | p>0.9999 |
| | | **Lick vs. R** | **p<0.0001** |

| | | | |
|---|---|---|---|
| | | **Lick vs. NR** | **p<0.0001** |
| | | Lick vs. Value | p>0.9999 |
| | | **Lick vs. RPE** | **p<0.0001** |
| | | **Lick vs. CE** | **p<0.0001** |
| | | **Lick vs. CD** | **p<0.0001** |
| | | R vs. NR | p>0.9999 |
| | | **R vs. Value** | **p<0.0001** |
| | | R vs. RPE | p>0.9999 |
| | | R vs. CE | p>0.9999 |
| | | R vs. CD | p>0.9999 |
| | | **NR vs. Value** | **p<0.0001** |
| | | **NR vs. RPE** | **p=0.0099** |
| | | NR vs. CE | p>0.9999 |
| | | NR vs. CD | p>0.9999 |
| | | **Value vs. RPE** | **p<0.0001** |
| | | **Value vs. CE** | **p<0.0001** |
| | | **Value vs. CD** | **p<0.0001** |
| | | RPE vs. CE | p>0.9999 |
| | | RPE vs. CD | p=0.3946 |
| | | CE vs. CD | p>0.9999 |
| 2e | One-Way ANOVA<br>Map Area Somas(S) vs Dendrites(D) vs Both(S+D)<br>*Bonferroni Correction for Multiple Comparisons*<br>n=8 parameters | **F (2.21)=4.605** | **p=0.0220** |
| | | **S vs. D** | **p=0.0184** |
| | | S vs. S+D | p=0.5595 |
| | | D vs. S+D | p=0.1503 |
| 2f | Paired T-test<br>Parameter Encoding % Somas vs Dendrites<br>n=12 animals | Encoding: t=0.6360, df=11 | p=0.5378 |
| 2g | Two-Way ANOVA<br>Factor A: Parameter Encoding<br>Factor B: Somas vs Dendrites<br>*Bonferroni Correction for Multiple Comparisons*<br>n=784 GLM+ somas and n=305 GLM+ dendrites from n=12 animals | **A: F(7,8696)=210.0** | **p<0.0001** |
| | | B: F(1, 8696)=0.2734 | p=0.6010 |
| | | **A-B: F(7,8696)=29.75** | **p<0.0001** |
| | | **Cue** | **p=0.0043** |
| | | **Lick** | **p<0.0001** |
| | | **R** | **p=0.0282** |
| | | NR | p>0.9999 |
| | | Value | p=0.7583 |
| | | **RPE** | **p<0.0001** |
| | | **CD** | **p<0.0001** |
| | | **CE** | **p=0.0223** |
| 2h | One-Way ANOVA<br>Spatial Correlations Soma-Soma(S-S) vs Dendrite-Dendrite(D-D) vs Dendrite-Soma (D-S)<br>*Bonferroni Correction for Multiple Comparisons*<br>n=56 comparisons S-S, 56 D-D, 64 S-D | **F(2,173)=27.72** | **p<0.0001** |
| | | **S-S vs. S-D** | **p=0.0038** |
| | | **S-S vs. D-D** | **p<0.0001** |
| | | **S-D vs. D-D** | **p<0.0001** |
| 2i-k | Two-Way ANOVA<br>Factor A: Parameter Spatial Map Correlations<br>Factor B: Soma-Soma (S-S) vs Dendrite-Dendrite (D-S) vs Dendrite-Soma (D-S)<br>*Bonferroni Correction for Multiple Comparisons*<br>n=7 (S, D) or 8 (D-S) comparisons per variable from n=12 mice | **F (7, 1992) = 35.22** | **p<0.0001** |
| | | **F (2, 1992) = 325.6** | **p<0.0001** |
| | | **F (14, 1992) = 8.519** | **p<0.0001** |
| | | S-S | |
| | | **Cue vs. Lick** | **p<0.0001** |
| | | Cue vs. R | p>0.9999 |
| | | Cue vs. NR | p=0.9115 |
| | | **Cue vs. Value** | **p=0.0021** |
| | | **Cue vs. RPE** | **p=0.0031** |
| | | **Cue vs. CE** | **p<0.0001** |
| | | **Cue vs. CD** | **p<0.0001** |
| | | **Lick vs. R** | **p<0.0001** |
| | | **Lick vs. NR** | **p<0.0001** |

| | | | |
|---|---|---|---|
| | | **Lick vs. Value** | **p=0.0005** |
| 2i-k | | **Lick vs. RPE** | **p=0.0003** |
| | | **Lick vs. CE** | **p=0.0367** |
| | | Lick vs. CD | p>0.9999 |
| | | R vs. NR | p>0.9999 |
| | | R vs. Value | p>0.9999 |
| | | R vs. RPE | p>0.9999 |
| | | R vs. CE | p=0.0664 |
| | | R vs. CD | p<0.0001 |
| | | NR vs. Value | p>0.9999 |
| | | NR vs. RPE | p>0.9999 |
| | | NR vs. CE | p=0.1007 |
| | | **NR vs. CD** | **p<0.0001** |
| | | Value vs. RPE | p>0.9999 |
| | | Value vs. CE | p>0.9999 |
| | | **Value vs. CD** | **p=0.0218** |
| | | RPE vs. CE | p>0.9999 |
| | | **RPE vs. CD** | **p=0.0154** |
| | | CE vs. CD | p=0.6305 |
| | | D-D | |
| | | **Cue vs. Lick** | **p=0.0001** |
| | | Cue vs. R | p>0.9999 |
| | | Cue vs. NR | p>0.9999 |
| | | **Cue vs. Value** | **p<0.0001** |
| | | Cue vs. RPE | p=0.2564 |
| | | Cue vs. CE | p>0.9999 |
| | | Cue vs. CD | p=0.3340 |
| | | **Lick vs. R** | **p=0.0373** |
| | | **Lick vs. NR** | **p<0.0001** |
| | | Lick vs. Value | p>0.9999 |
| | | Lick vs. RPE | p>0.9999 |
| | | Lick vs. CE | p=0.1309 |
| | | Lick vs. CD | p=0.9376 |
| | | **R vs. NR** | **p=0.0308** |
| | | **R vs. Value** | **p=0.0037** |
| | | R vs. RPE | p>0.9999 |
| | | R vs. CE | p>0.9999 |
| | | R vs. CD | p>0.9999 |
| | | **NR vs. Value** | **p<0.0001** |
| | | **NR vs. RPE** | **p=0.0003** |
| | | **NR vs. CE** | **p=0.0075** |
| | | **NR vs. CD** | **p=0.0004** |
| | | Value vs. RPE | p=0.2251 |
| | | **Value vs. CE** | **p=0.0161** |
| | | Value vs. CD | p=0.1709 |
| | | RPE vs. CE | p>0.9999 |
| | | RPE vs. CD | p>0.9999 |
| | | CE vs. CD | p>0.9999 |
| | | D-S | |
| | | Cue vs. Lick | p>0.9999 |
| | | Cue vs. R | p=0.9840 |
| | | **Cue vs. NR** | **p<0.0001** |
| | | Cue vs. Value | p>0.9999 |
| | | Cue vs. RPE | p=0.4289 |

| | | | |
|---|---|---|---|
| | | Cue vs. CE | $p>0.9999$ |
| 2i-k | | Cue vs. CD | $p>0.9999$ |
| | | Lick vs. R | $p=0.7926$ |
| | | **Lick vs. NR** | **$p<0.0001$** |
| | | Lick vs. Value | $p>0.9999$ |
| | | Lick vs. RPE | $p=0.3371$ |
| | | Lick vs. CE | $p>0.9999$ |
| | | Lick vs. CD | $p>0.9999$ |
| | | **R vs. NR** | **$p<0.0001$** |
| | | R vs. Value | $p>0.9999$ |
| | | R vs. RPE | $p>0.9999$ |
| | | R vs. CE | $p>0.9999$ |
| | | **R vs. CD** | **$p=0.0122$** |
| | | **NR vs. Value** | **$p<0.0001$** |
| | | **NR vs. RPE** | **$p<0.0001$** |
| | | **NR vs. CE** | **$p<0.0001$** |
| | | **NR vs. CD** | **$p<0.0001$** |
| | | Value vs. RPE | $p>0.9999$ |
| | | Value vs. CE | $p>0.9999$ |
| | | **Value vs. CD** | **$p=0.0245$** |
| | | RPE vs. CE | $p>0.9999$ |
| | | **RPE vs. CD** | **$p=0.0035$** |
| | | CE vs. CD | $p>0.9999$ |
| 3a | | **A: $F (3, 704) = 46.60$** | **$p<0.0001$** |
| | Two-Way ANOVA | **B: $F (1, 704) = 32.32$** | **$p<0.0001$** |
| | Factor A: Time Window | **A-B: $F (3 , 704) = 20.07$** | **$p<0.0001$** |
| | Factor B: CD vs Control | Pre | $p>0.9999$ |
| | *Bonferroni Correction for Multiple Comparisons* | Cue | $p>0.9999$ |
| | n=92 Excited CD Cells from n=13 animals | **Rew** | **$p<0.0001$** |
| | | **Late** | **$p<0.0001$** |
| | | **A: $F (3, 544) = 16.50$** | **$p<0.0001$** |
| | Two-Way ANOVA | **B: $F (1, 544) = 35.08$** | **$p<0.0001$** |
| | Factor A: Time Window | **A-B: $F (3, 544) = 9.481$** | **$p<0.0001$** |
| | Factor B: CD vs Control | Pre | $p>0.9999$ |
| | *Bonferroni Correction for Multiple Comparisons* | Cue | $p>0.9999$ |
| | n=69 Inhibited CD Cells from n=13 animals | **Rew** | **$p<0.0001$** |
| | | **Late** | **$p<0.0001$** |
| 3b | | **A: $F (3, 568) = 24.93$** | **$p<0.0001$** |
| | Two-Way ANOVA | **B: $F (1, 568) = 28.71$** | **$p<0.0001$** |
| | Factor A: Time Window | **A-B: $F (3, 568) = 4.193$** | **$p=0.0060$** |
| | Factor B: CE vs Control | Pre | $p=0.9827$ |
| | *Bonferroni Correction for Multiple Comparisons* | **Cue** | **$p=0.0486$** |
| | n=72 Excited CE Cells from n=13 animals | **Rew** | **$p=0.0013$** |
| | | **Late** | **$p<0.0001$** |
| | | **A: $F (3, 288) = 3.501$** | **$p=0.0159$** |
| | Two-Way ANOVA | **B: $F (1, 288) = 20.41$** | **$p<0.0001$** |
| | Factor A: Time Window | **A-B: $F (3, 216) = 5.328$** | **$p=0.0014$** |
| | Factor B: CE vs Control | Pre | $p=0.8972$ |
| | *Bonferroni Correction for Multiple Comparisons* | Cue | $p=0.5536$ |
| | n=37 Inhibited CE Cells from n=13 animals | **Rew** | **$p=0.0326$** |
| | | **Late** | **$p<0.0001$** |
| 3d | Unpaired T-test<br>Peak time CD > CE<br>n=151 CD cells, 109 CE cells from n=13 animals | **$t=2.049$, $df=286$** | **$p=0.0207$** |

| | | | |
|---|---|---|---|
| 3e | <u>Two-Way ANOVA</u> | **A: $F (3, 896) = 71.92$** | **$p<0.0001$** |
| | Factor A: Time Window | **B: $F (1, 896) = 42.79$** | **$p<0.0001$** |
| | Factor B: Value Cell Activity H-H vs L-L | **A-B: $F (3, 896) = 13.29$** | **$p<0.0001$** |
| | *Bonferroni Correction for Multiple Comparisons* | Pre | $p=0.6494$ |
| | n=113 Excited Value Cells from n=13 animals | Cue | $p=0.3744$ |
| | | **Rew** | **$p<0.0001$** |
| | | **Late** | **$p<0.0001$** |
| | <u>Two-Way ANOVA</u> | **A: $F (3, 368) = 13.55$** | **$p<0.0001$** |
| | Factor A: Time Window | **B: $F (1, 368) = 31.25$** | **$p<0.0001$** |
| | Factor B: Value Cell Activity H-H vs L-L | **A-B: $F (3, 368) = 8.477$** | **$p<0.0001$** |
| | *Bonferroni Correction for Multiple Comparisons* | Pre | $p=0.9266$ |
| | n=47 Inhibited Value Cells from n=13 animals | Cue | $p=0.6217$ |
| | | **Rew** | **$p<0.0001$** |
| | | **Late** | **$p<0.0001$** |
| 3f | <u>Two-Way ANOVA</u> | **A: $F (2, 360) = 24.28$** | **$p<0.0001$** |
| | Factor A: Time Window | **B: $F (1, 360) = 13.86$** | **$p=0.0002$** |
| | Factor B: RPE Cell Activity H-L vs L-H | **A-B: $F (2, 360) = 4.713$** | **$p=0.0095$** |
| | *Bonferroni Correction for Multiple Comparisons* | Pre | $p=0.9767$ |
| | n=61 Excited RPE Cells from n=13 animals | **Rew** | **$p=0.0410$** |
| | | **Late** | **$p<0.0001$** |
| | <u>Two-Way ANOVA</u> | **A: $F (2, 180) = 13.12$** | **$p<0.0001$** |
| | Factor A: Time Window | **B: $F (1, 180) = 9.814$** | **$p=0.0020$** |
| | Factor B: RPE Cell Activity H-L vs L-H | A-B: $F (2, 180) = 2.745$ | $p=0.0669$ |
| | *Bonferroni Correction for Multiple Comparisons* | Pre | $p=0.9061$ |
| | n=31 Inhibited RPE Cells from n=13 animals | **Rew** | **$p=0.0005$** |
| | | **Late** | **$p=0.0092$** |
| 3g | <u>Two-Way ANOVA</u> | **A: $F (3, 828) = 41.30$** | **$p<0.0001$** |
| | Factor A: Time Window | **B: $F (1, 828) = 17.57$** | **$p<0.0001$** |
| | Factor B: CD Somas vs Dendrites | **A-B: $F (3, 828) = 3.564$** | **$p=0.0129$** |
| | *Bonferroni Correction for Multiple Comparisons* | Pre | $p>0.9999$ |
| | n=161 CD somas and n=48 dendrites | Cue | $p>0.9999$ |
| | | Rew | $p=0.0512$ |
| | | **Late** | **$p<0.0001$** |
| 3h | <u>Two-Way ANOVA</u> | **$F (3, 620) = 46.05$** | **$p<0.0001$** |
| | Factor A: Time Window | **$F (1, 620) = 18.38$** | **$p=0.0272$** |
| | Factor B: CE Somas vs Dendrites | **$F (3, 620) = 3.013$** | **$p=0.0428$** |
| | *Bonferroni Correction for Multiple Comparisons* | Pre | $p>0.9999$ |
| | n=109 CE somas and n=45 dendrites | Cue | $p>0.9999$ |
| | | Rew | $p>0.0999$ |
| | | **Late** | **$p=0.0016$** |
| 3i | <u>Two-Way ANOVA</u> | **A: $F (3, 656) = 14.51$** | **$p<0.0001$** |
| | Factor A: Time Window | **B: $F (1, 656) = 5.663$** | **$p=0.0176$** |
| | Factor B: Value Somas vs Dendrites | A-B: $F (3, 656) = 2.597$ | $p=0.0514$ |
| | *Bonferroni Correction for Multiple Comparisons* | Pre | $p=0.2644$ |
| | n=113 excited Value somas and n=53 dendrites | Cue | $p=0.1432$ |
| | | Rew | $p=0.2507$ |
| | | **Late** | **$p=0.0318$** |
| 3j | <u>Two-Way ANOVA</u> | **A: $F (2, 381) = 29.80$** | **$p<0.0001$** |
| | Factor A: Time Window | **B: $F (1, 381) = 4.250$** | **$p=0.0399$** |
| | Factor B: RPE Somas vs Dendrites | **A-B: $F (2, 381) = 3.711$** | **$p=0.0253$** |
| | *Bonferroni Correction for Multiple Comparisons* | Pre | $p=0.8793$ |

| | | |
|---|---|---|
| | n=92 RPE somas and n=37 dendrites | Rew $p=0.7454$<br>**Late $p=0.0008$** |
| 3k | Two-Way ANOVA<br>Factor A: Task Parameter<br>Factor B: Somas vs Dendrites<br>*Bonferroni Correction for Multiple Comparisons*<br>Cue n=116 somas and n=21 dendrites<br>Lick n=277 somas and n=83 dendrites<br>R n=94 somas and n=39 dendrites<br>NR n=43 somas and n=53 dendrites | **A: $F (3, 718) = 10.99$ $p<0.0001$**<br>B: $F (1, 718) = 0.5495$ $p=0.4983$<br>A-B: $F (3, 718) = 1.097$ $p=0.3290$<br>Cue $p=0.3993$<br>Lick $p>0.9999$<br>R $p>0.9999$<br>NR $p>0.9999$ |
| 4c | Repeated-Measures One-Way ANOVA<br>Distance from cell center X-direction<br>*Bonferroni Correction for Multiple Comparisons*<br>Average from n=5 runs of cells from n=2 animals | **$F (3, 12) = 17.95$ $p<0.0001$**<br>**0 vs. 1 $p=0.0002$**<br>**0 vs. 2 $p=0.0003$**<br>**0 vs. 3 $p=0.0012$**<br>1 vs. 2 $p>0.9999$<br>1 vs. 3 $p>0.9999$<br>2 vs. 3 $p>0.9999$] |
| | Repeated-Measures One-Way ANOVA<br>Distance from cell center Y-direction<br>*Bonferroni Correction for Multiple Comparisons*<br>Average from n=5 runs of cells from n=2 animals | **$F (3, 12) = 20.12$ $p<0.0001$**<br>**0 vs. 1 $p<0.0001$**<br>**0 vs. 2 $p=0.0005$**<br>**0 vs. 3 $p=0.0010$**<br>1 vs. 2 $p>0.9999$<br>1 vs. 3 $p=0.5839$<br>2 vs. 3 $p>0.9999$ |
| 4f | Unpaired T-test<br>Peak time ChRmine > mScarlet<br>n=7 ChRmine and n=4 mScarlet animals | **Midpoint: $t=1.909$, $df=9$ $p= 0.0443$** |
| 4g | Two-Way ANOVA<br>Factor A: ChRmine vs mScarlet<br>Factor B: Stim vs No Stim Pre-Reversal<br>*Bonferroni Correction for Multiple Comparisons*<br>n=7 ChRmine and n=4 mScarlet animals | A: $F (1, 18) = 0.8818$ $p=0.3601$<br>B: $F (1, 18) = 0.6207$ $p=0.4410$<br>A-B: $F (1, 18) = 0.01702$ $p=0.8977$<br>ChRmine<br>No Stim vs. Stim $p>0.9999$<br>mScarlet<br>No Stim vs. Stim $p>0.9999$<br>No Stim<br>ChRmine vs. mScarlet $p>0.9999$<br>Stim<br>ChRmine vs. mScarlet $p>0.9999$ |
| 4h | Two-Way ANOVA<br>Factor A: ChRmine vs mScarlet<br>Factor B: Stim vs No Stim Pre-Reversal<br>*Bonferroni Correction for Multiple Comparisons*<br>n=5 ChRmine and n=4 mScarlet animals | A: $F (1, 14) = 4.396$ $p=0.0547$<br>B: $F (1, 14) = 0.004057$ $p=0.9501$<br>A-B: $F(1, 14) = 0.2437$ $p=0.6292$<br>ChRmine<br>No Stim vs. Stim $p>0.9999$<br>mScarlet<br>No Stim vs. Stim $p>0.9999$<br>No Stim<br>ChRmine vs. mScarlet $p=0.5302$<br>Stim<br>ChRmine vs. mScarlet $p>0.9999$ |

| | | | |
|---|---|---|---|
| ED1a | <u>Two-Way ANOVA</u><br>Factor A: Lobule<br>Factor B: Parameter Encoding<br>*Bonferroni Correction for Multiple Comparisons*<br>n=13 animals, n=101 cells V, 412 cells VIa, 134 cells VIb, 105 cells Sim, 113 cells Crus 1<br>*With Fig2C* | A: $F(4,6880)=0.3486$ | $p=0.8451$ |
| | | **B: $F(7,6880)=147.3$** | **$p<0.0001$** |
| | | **A-B: $F(286880)=21.34$** | **$p<0.0001$** |
| | | Cue | |
| | | V vs. VIa | $p>0.9999$ |
| | | V vs. VIb | $p=0.1443$ |
| | | **V vs. Sim** | **$p=0.0195$** |
| | | **V vs. Crus1** | **$p=0.0013$** |
| | | VIa vs. VIb | $p=0.9449$ |
| | | VIa vs. Sim | $p=0.1168$ |
| | | **VIa vs. Crus1** | **$p=0.0052$** |
| | | VIb vs. Sim | $p>0.9999$ |
| | | VIb vs. Crus1 | $p>0.9999$ |
| | | Sim vs. Crus1 | $p>0.9999$ |
| | | Lick | |
| | | V vs. VIa | $p>0.9999$ |
| | | V vs. VIb | $p>0.9999$ |
| | | V vs. Sim | $p>0.9999$ |
| | | **V vs. Crus1** | **$p<0.0001$** |
| | | VIa vs. VIb | $p=0.2483$ |
| | | VIa vs. Sim | $p>0.9999$ |
| | | **VIa vs. Crus1** | **$p<0.0001$** |
| | | VIb vs. Sim | $p=0.4665$ |
| | | **VIb vs. Crus1** | **$p=0.0016$** |
| | | **Sim vs. Crus1** | **$p<0.0001$** |
| | | R | |
| | | **V vs. VIa** | **$p=0.0030$** |
| | | **V vs. VIb** | **$p=0.0798$** |
| | | **V vs. Sim** | **$p=0.0126$** |
| | | **V vs. Crus1** | **$p<0.0001$** |
| | | VIa vs. VIb | $p>0.9999$ |
| | | VIa vs. Sim | $p>0.9999$ |
| | | VIa vs. Crus1 | $p=0.3506$ |
| | | VIb vs. Sim | $p>0.9999$ |
| | | VIb vs. Crus1 | $p=0.3066$ |
| | | Sim vs. Crus1 | $p>0.999$ |
| | | NR | |
| | | **V vs. VIa** | **$p<0.0001$** |
| | | V vs. VIb | $p>0.9999$ |
| | | V vs. Sim | $p>0.9999$ |
| | | V vs. Crus1 | $p>0.9999$ |
| | | **VIa vs. VIb** | **$p<0.0001$** |
| | | **VIa vs. Sim** | **$p<0.0001$** |
| | | **VIa vs. Crus1** | **$p<0.0001$** |
| | | VIb vs. Sim | $p>0.9999$ |
| | | VIb vs. Crus1 | $p>0.9999$ |
| | | Sim vs. Crus1 | $p>0.9999$ |
| | | Value | |
| | | V vs. VIa | $p=0.0958$ |
| | | **V vs. VIb** | **$p<0.0001$** |
| | | **V vs. Sim** | **$p=0.0005$** |
| | | **V vs. Crus1** | **$p=0.0003$** |
| | | **VIa vs. VIb** | **$p<0.0001$** |
| | | **VIa vs. Sim** | **$p<0.0001$** |
| | | VIa vs. Crus1 | $p=0.0762$ |

| | | | |
|---|---|---|---|
| ED1a | | VIb vs. Sim | $p>0.9999$ |
| | | **VIb vs. Crus1** | **$p<0.0001$** |
| | | **Sim vs. Crus1** | **$p<0.0001$** |
| | | RPE | |
| | | V vs. VIa | $p=0.5717$ |
| | | V vs. VIb | $p=0.2793$ |
| | | V vs. Sim | $p>0.9999$ |
| | | V vs. Crus1 | $p=0.1096$ |
| | | **VIa vs. VIb** | **$p<0.0001$** |
| | | **VIa vs. Sim** | **$p=0.0321$** |
| | | **VIa vs. Crus1** | **$p<0.0001$** |
| | | VIb vs. Sim | $p>0.9999$ |
| | | VIb vs. Crus1 | $p>0.9999$ |
| | | Sim vs. Crus1 | $p=0.7991$ |
| | | CE | |
| | | V vs. VIa | $p>0.9999$ |
| | | V vs. VIb | $p>0.9999$ |
| | | V vs. Sim | $p>0.9999$ |
| | | V vs. Crus1 | $p>0.9999$ |
| | | VIa vs. VIb | $p>0.9999$ |
| | | VIa vs. Sim | $p>0.9999$ |
| | | VIa vs. Crus1 | $p>0.9999$ |
| | | VIb vs. Sim | $p>0.9999$ |
| | | VIb vs. Crus1 | $p>0.9999$ |
| | | Sim vs. Crus1 | $p>0.9999$ |
| | | CD | |
| | | V vs. VIa | $p>0.9999$ |
| | | **V vs. VIb** | **$p<0.0001$** |
| | | **V vs. Sim** | **$p<0.0001$** |
| | | **V vs. Crus1** | **$p=0.0008$** |
| | | **VIa vs. VIb** | **$p<0.0001$** |
| | | **VIa vs. Sim** | **$p<0.0001$** |
| | | **VIa vs. Crus1** | **$p=0.0072$** |
| | | VIb vs. Sim | $p=0.6782$ |
| | | **VIb vs. Crus1** | **$p=0.0426$** |
| | | Sim vs. Crus1 | $p>0.9999$ |
| ED2b | Two-Way ANOVA | A: $F (1, 228) = 0.2312$ | $p=0.6311$ |
| | Factor A: Time Window | **B: $F (1, 228) = 15.16$** | **$p<0.0001$** |
| | Factor B: Excited vs Inhibited Cue | **A-B: $F (1, 228) = 67.86$** | **$p<0.0001$** |
| | *Bonferroni Correction for Multiple Comparisons* | Pre vs. Cue | |
| | $n=50$ excited and $n=66$ inhibited Cue Somas | **Excited** | **$p<0.0001$** |
| | from $n=13$ animals | **Inhibited** | **$p<0.0001$** |
| ED2c | | **A: $F (3, 1100) = 10.09$** | **$p<0.0001$** |
| | | **B: $F (1, 1100) = 197.0$** | **$p<0.0001$** |
| | | **A-B: $F (3, 1100) = 48.10$** | **$p<0.0001$** |
| | | Excited | |
| | Two-Way ANOVA | Pre vs. Cue | $p>0.9999$ |
| | Factor A: Time Window | **Pre vs. Rew** | **$p<0.0001$** |
| | Factor B: Excited vs Inhibited Lick | **Pre vs. Late** | **$p=0.0207$** |
| | *Bonferroni Correction for Multiple Comparisons* | **Cue vs. Rew** | **$p<0.0001$** |
| | $n=163$ excited and $n=114$ inhibited Lick Somas | Cue vs. Late | $p=0.5164$ |
| | from $n=13$ animals | **Rew vs. Late** | **$p=0.0004$** |
| | | Inhibited | |
| | | Pre vs. Cue | $p>0.9999$ |
| | | **Pre vs. Rew** | **$p<0.0001$** |
| | | **Pre vs. Late** | **$p<0.0001$** |

| | | |
|---|---|---|
| ED2c | | **Cue vs. Rew** **$p<0.0001$**<br>**Cue vs. Late** **$p<0.0001$**<br>Rew vs. Late $p=0.2769$ |
| ED2d | Two-Way ANOVA<br>Factor A: Time Window<br>Factor B: Excited vs Inhibited R<br>*Bonferroni Correction for Multiple Comparisons*<br>n=52 excited and n=42 inhibited R Somas from n=13 animals | A: $F (1, 184) = 1.740$ $p=0.1888$<br>**B: $F (1, 184) = 71.11$** **$p<0.0001$**<br>**A-B: $F (1, 184) = 73.55$** **$p<0.0001$**<br>Pre vs. Rew<br>**Excited** **$p<0.0001$**<br>**Inhibited** **$p<0.0001$** |
| ED2e | Two-Way ANOVA<br>Factor A: Time Window<br>Factor B: Excited vs Inhibited NR<br>*Bonferroni Correction for Multiple Comparisons*<br>n=22 excited and n=24 inhibited NR Somas from n=13 animals | **A: $F (1, 88) = 8,758$** **$p=0.0043$**<br>**B: $F (1, 88) = 44.32$** **$p<0.0001$**<br>**A-B: $F (1, 88) = 57.59$** **$p<0.0001$**<br>Pre vs. Rew<br>**Excited** **$p<0.0001$**<br>**Inhibited** **$p=0.0022$** |
| ED3b | Two-Way ANOVA<br>Factor A: Time Window<br>Factor B: Excited vs Inhibited Cue<br>*Bonferroni Correction for Multiple Comparisons*<br>n=10 excited and n=11 inhibited Cue Dendrites from n=12 animals | A: $F (1, 38) = 0.5283$ $p=0.4718$<br>B: $F (1, 38) = 1.832$ $p=0.1838$<br>**A-B: $F (1, 38) = 6.695$** **$p=0.0136$**<br>Pre vs. Cue<br>Excited $p=0.4129$<br>**Inhibited** **$p=0.0427$** |
| ED3c | Two-Way ANOVA<br>Factor A: Time Window<br>Factor B: Excited vs Inhibited Lick<br>*Bonferroni Correction for Multiple Comparisons*<br>n=64 excited and n=19 inhibited Lick Dendrites from n=12 animals | A: $F (3, 324) = 0.3607$ $p=0.7814$<br>**B: $F (1, 324) = 58.57$** **$p<0.0001$**<br>**A-B: $F (3, 324) = 15.01$** **$p<0.0001$**<br>Excited<br>Pre vs. Cue $p>0.9999$<br>**Pre vs. Rew** **$p<0.0001$**<br>**Pre vs. Late** **$p<0.0001$**<br>**Cue vs. Rew** **$p<0.0001$**<br>**Cue vs. Late** **$p<0.0001$**<br>Rew vs. Late $p>0.9999$<br>Inhibited<br>Pre vs. Cue $p>0.9999$<br>Pre vs. Rew $p=0.1222$<br>**Pre vs. Late** **$p=0.0226$**<br>Cue vs. Rew $p=0.3961$<br>Cue vs. Late $p=0.0933$<br>Rew vs. Late $p>0.9999$ |
| ED3d | Two-Way ANOVA<br>Factor A: Time Window<br>Factor B: Excited vs Inhibited R<br>*Bonferroni Correction for Multiple Comparisons*<br>n=27 excited and n=12 inhibited R Dendrites from n=12 animals | **A: $F (1, 74) = 4.914$** **$p=0.0297$**<br>**B: $F (1, 74) = 18.00$** **$p<0.0001$**<br>**A-B: $F (1, 74) = 18.26$** **$p<0.0001$**<br>Pre vs. Rew<br>Excited $p=0.4410$<br>**Inhibited** **$p<0.0001$** |
| ED3e | Two-Way ANOVA<br>Factor A: Time Window<br>Factor B: Excited vs Inhibited NR<br>*Bonferroni Correction for Multiple Comparisons*<br>n=28 excited and n=25 inhibited NR Dendrites from n=12 animals | **A: $F (1, 102) = 3.620$** **$p=0.0599$**<br>**B: $F (1, 102) = 38.45$** **$p<0.0001$**<br>**A-B: $F (1, 102) = 48.88$** **$p<0.0001$**<br>Pre vs. Rew<br>**Excited** **$p<0.0001$**<br>**Inhibited** **$p=0.0014$** |
| ED3g | Two-Way ANOVA<br>Factor A: Time Window<br>Factor B: Value Dendrite Activity H-H vs L-L<br>*Bonferroni Correction for Multiple Comparisons*<br>n=53 Excited Value Dendrites from n=12 animals | **A: $F (3, 416) = 34.97$** **$p<0.0001$**<br>**B: $F (1, 416) = 4.694$** **$p=0.0308$**<br>A-B: $F (3, 416) = 2.123$ $p=0.0966$<br>Pre $p=0.4243$<br>Cue $p=0.3955$<br>**Rew** **$p=0.0486$** |

| | | | |
|---|---|---|---|
| ED3g | | **Late** | **p=0.0166** |
| | <u>Two-Way ANOVA</u> | A: F (3, 96) = 0.1969 | p=0.8983 |
| | Factor A: Time Window | **B: F (1, 96) = 10.04** | **p=0.0021** |
| | Factor B: Value Dendrite Activity H-H vs L-L | A-B: F (3, 96) = 2.165 | p=0.0971 |
| | *Bonferroni Correction for Multiple Comparisons* | Pre | p=0.9096 |
| | n=13 Inhibited Value Dendrites from n=12 animals | Cue | p=0.4019 |
| | | **Rew** | **p=0.0108** |
| | | **Late** | **p=0.0033** |
| ED3h | | **A: F (2, 132) = 9.856** | **p=0.0001** |
| | <u>Two-Way ANOVA</u> | B: F (1, 132) = 0.06094 | p=0.8054 |
| | Factor A: Time Window | A-B: F (2, 132) = 0.4373 | p=0.6467 |
| | Factor B: RPE Dendrite Activity H-L vs L-H | Pre | p=0.9467 |
| | *Bonferroni Correction for Multiple Comparisons* | Rew | p=0.6982 |
| | n=23 Inhibited RPE Dendrites from n=12 animals | Late | p=0.3787 |
| | <u>Two-Way ANOVA</u> | A: F (2, 78) = 1.481 | p=0.2336 |
| | Factor A: Time Window | **B: F (1, 78) = 16.68** | **p=0.0001** |
| | Factor B: RPE Cell Activity H-L vs L-H | **A-B: F (2, 78) = 6.449** | **p=0.0026** |
| | *Bonferroni Correction for Multiple Comparisons* | Pre | p=0.7715 |
| | n=14 Inhibited RPE Dendrites from n=12 animals | **Rew** | **p<0.0001** |
| | | **Late** | **p=0.0353** |
| ED3i | <u>Two-Way ANOVA</u> | **A: F (3, 304) = 32.27** | **p<0.0001** |
| | Factor A: Time Window | B: F (1, 304) = 0.5838 | p=0.4454 |
| | Factor B: CE vs Control | A-B: F (3, 304) = 0.3186 | p=0.8120 |
| | *Bonferroni Correction for Multiple Comparisons* | Pre | p=0.8435 |
| | n=39 Excited CE Dendrites from n=12 animals | Cue | p=0.7945 |
| | | Rew | p=0.3374 |
| | | Late | p=0.4911 |
| | <u>Two-Way ANOVA</u> | A: F (3, 40) = 1.682 | p=0.1863 |
| | Factor A: Time Window | B: F (1, 40) = 0.4860 | p=0.4898 |
| | Factor B: CE vs Control | A-B: F (3, 40) = 0.3558 | p=0.7852 |
| | *Bonferroni Correction for Multiple Comparisons* | Pre | p=0.9372 |
| | n=16 Inhibited CE Dendrites from n=12 animals | Cue | p=0.9211 |
| | | Rew | p=0.6932 |
| | | Late | p=0.2471 |
| ED3j | | **A: F (3, 240) = 30.06** | **p<0.0001** |
| | <u>Two-Way ANOVA</u> | B: F (1, 240) = 3.822 | p=0.0517 |
| | Factor A: Time Window | A-B: F (3, 240) = 1.241 | p=0.2954 |
| | Factor B: CD vs Control | Pre | p=0.9172 |
| | *Bonferroni Correction for Multiple Comparisons* | Cue | p=0.9872 |
| | n=31 Excited CD Dendrites from n=12 animals | **Rew** | **p=0.0434** |
| | | Late | p=0.0668 |
| | | **A: F (3, 128) = 2.392** | **p=0.0716** |
| | <u>Two-Way ANOVA</u> | **B: F (1, 128) = 11.09** | **p=0.0011** |
| | Factor A: Time Window | **A-B: F (3, 128) = 3.324** | **p=0.0219** |
| | Factor B: CE vs Control | Pre | p=0.8972 |
| | *Bonferroni Correction for Multiple Comparisons* | Cue | p=0.9537 |
| | n=17 Inhibited CD Dendrites from n=12 animals | **Rew** | **p=0.0008** |
| | | **Late** | **p=0.0030** |
